# AI-POWERED FRAMEWORK FOR AUTOMATED PLOT QUALITY ASSESSMENT USING RGB DRONE IMAGERY: DEMONSTRATION ACROSS CASSAVA, BANANA, AND COMMON BEAN TRIALS

**DOI:** 10.64898/2026.12.16.774619

**Authors:** Alejandro Arteaga, Jason Castaño, Jorge Casas, Trushar Shah, Chike Ugoji, Margaret Karanja, Ismail Rabbi, Hapson Mushoriwa, Michael Gomez Selvaraj

## Abstract

Early-stage plot quality assessment is critical for evaluating crop establishment, identifying weed competition, and supporting timely management decisions in breeding and agronomic trials. Visual scoring and manual plant counting are labor-intensive, subjective, and difficult to scale. This study presents an integrated AI-based framework for automated plot quality assessment using UAV RGB orthomosaics, combining object detection, foundation-model segmentation, and RGB vegetation analysis to derive agronomically meaningful indicators.

A YOLO-based model detected and counted individual plants, while the Segment Anything Model (SAM) refined plant boundaries through pixel-level segmentation, enabling estimation of plant area and within-plot spatial variability. Crop greenness was quantified with the Visible Atmospherically Resistant Index (VARI), and weed coverage was estimated by identifying vegetation outside segmented crop regions. These outputs yielded four plot-level indicators: plant stand, spatial uniformity, crop greenness, and weed pressure, which together support an overall assessment of plot quality.

The framework was evaluated on banana, cassava, and common bean datasets representing contrasting crop architectures and heterogeneous field conditions with varying soil background, plant size, and weed pressure. YOLO models achieved mAP@50 of up to 0.90 and mAP@50–95 of up to 0.60, with strong recall for plant detection and counting. Combining YOLO, SAM, and RGB vegetation analysis provided structural and spectral information beyond plant counts.

The framework transforms UAV RGB imagery into interpretable indicators of crop establishment and early plot condition, offering a scalable, cost-effective approach for high-throughput field phenotyping and linking computer vision outputs to plot-level evaluation in breeding and agronomic trials.

**Core Ideas:**

- Development of an integrated AI framework for automated early-stage plot quality assessment using UAV-RGB orthomosaics.
- Integration of plant stand, spatial uniformity, crop greenness, and weed pressure into a holistic plot quality assessment.
- YOLO-based crop detection enables automated plant counting and stand establishment assessment across multiple crops.
- SAM-assisted segmentation enables plant-level area extraction and within-plot uniformity assessment.
- RGB vegetation indices support automated estimation of crop greenness and weed coverage without requiring multispectral imagery.
- The framework translates computer vision outputs into agronomically interpretable plot-quality indicators, supporting scalable field phenotyping and decision-making in breeding and agronomic trials.

**PLAIN LANGUAGE SUMMARY:** Assessing how well crops establish in field trials usually means inspecting plots visually and counting plants by hand, which is slow and varies between observers. We developed an automated system that combines drone RGB images and artificial intelligence to assess early plot quality. It was tested in banana, cassava, and common bean trials. The system detects and counts plants, measures differences in plant growth within a plot, evaluates crop greenness, and estimates weed coverage. These measurements are combined into an overall assessment of plot quality, giving more information than plant counting or vegetation analysis alone. The approach performed consistently across crops with different plant structures and field backgrounds. This work shows how drone imagery and AI can offer a faster, scalable, and more objective way to monitor field trials, helping researchers and breeders identify poor establishment and make timely decisions during early crop growth.

## 1 INTRODUCTION

The adoption of unmanned aerial vehicles (UAVs) has transformed field-based phenotyping by enabling rapid, non-destructive, and scalable assessment of crop performance across breeding, agronomic, and biological product evaluation trials (Mora et al., 2024; Pathak et al., 2022). Combined with advances in computer vision and artificial intelligence (AI), UAV imagery has been successfully used to quantify a wide range of traits, including plant population, canopy architecture, crop vigor, disease symptoms, and yield-related characteristics (Nascimento et al., 2025; Wu et al., 2026; Zhu et al., 2024). These technologies have significantly increased phenotyping throughput and reduced the labor requirements associated with traditional field measurements, making them increasingly important tools for modern crop improvement programs.

Despite these advances, many critical field decisions continue to rely on expert visual assessment (Hein et al., 2021). Breeders, agronomists, and field technicians routinely evaluate experimental plots based on multiple factors simultaneously, including stand establishment, plant uniformity, canopy vigor, weed pressure, and overall field condition. These assessments are often used to determine whether a plot is suitable for downstream analysis, whether treatment responses can be reliably interpreted, or whether plots should be excluded from further evaluation. While individual components of these assessments can sometimes be measured independently, there is currently no standardized framework for integrating them into a single objective metric derived from UAV imagery (Machwitz et al., 2021). In this study, we define Plot Quality as a novel UAV-derived composite phenotype that integrates multiple indicators of crop establishment and field condition into a single measure representing the overall suitability of a plot for breeding and agronomic evaluation. Unlike traditional phenotypic traits that describe specific plant attributes, Plot Quality captures the combined effects of stand establishment, crop uniformity, canopy development, and weed interference on the reliability of experimental observations. As such, it provides a holistic characterization of plot condition that closely reflects how field experts evaluate experimental quality in practice.

Accurate assessment of plot quality is particularly important in breeding programs, agronomic trials, and biofertilizer evaluations. Poor crop establishment, uneven plant populations, irregular growth patterns, lodging, weed infestation, and environmental heterogeneity can obscure treatment effects and introduce substantial experimental error (Aparicio et al., 2024). In breeding programs, low-quality plots may mask genetic potential and reduce selection accuracy. Similarly, in biofertilizer and biological product screening trials, variability caused by poor plot conditions can confound treatment responses and hinder the identification of superior microbial strains, formulations, or management strategies (Berry et al., 2021). Automated and objective plot quality assessment therefore has the potential to improve experimental precision, increase statistical power, and support more reliable decision-making across locations and seasons.

Recent advances in AI and computer vision have enabled automated extraction of phenotypic information from UAV imagery through object detection, semantic segmentation, and instance segmentation approaches (Girshick et al., 2014; Oehme et al., 2026; Redmon et al., 2016; Ren et al., 2015). These methods have demonstrated strong performance for tasks such as plant detection, stand counting, canopy characterization, weed identification, and disease monitoring across diverse cropping systems (Bazrafkan & Hoyos-Villegas, 2026; Neupane et al., 2019; Vong et al., 2021; Wu et al., 2026). However, robust plot-level assessment remains challenging under real field conditions. Variations in illumination, spatial resolution, soil background, weed presence, plant overlap, and heterogeneous canopy structures frequently reduce model robustness and limit transferability across environments (Wu et al., 2026; Zhu et al., 2024). Furthermore, most existing approaches focus on individual phenotypic traits rather than integrating multiple indicators required to characterize overall plot condition.

Consequently, a critical gap remains between the outputs generated by computer vision models and the information required for practical breeding and agronomic decision-making. Existing methodologies can successfully quantify specific traits, yet they do not provide a comprehensive framework for evaluating overall plot suitability and experimental reliability. To address this gap, we developed and validated an AI-powered Plot Quality Index (PQI) framework that integrates stand establishment, plant uniformity, canopy vigor, and weed pressure from UAV RGB imagery into a single interpretable metric. To our knowledge, this is the first study to formalize Plot Quality as a UAV-derived phenotype and provide an end-to-end framework for its automated assessment in breeding and agronomic trials. The proposed approach bridges the gap between computer vision outputs and practical field decision-making, enabling scalable, objective, and high-throughput plot evaluation for modern phenotyping applications.

## 2 MATERIALS AND METHODS

### 2.1 Study Sites and Dataset Characteristics

The dataset was collected from breeding trials conducted at two research sites located in contrasting agroecological regions of Africa and Latin America, to capture a broad range of environmental and agronomic conditions. Cassava datasets were obtained from breeding trials conducted at the International Institute of Tropical Agriculture (IITA) in Ibadan, Nigeria, whereas banana and common bean datasets were collected from breeding trials conducted at the headquarters of the Alliance of Bioversity International and CIAT (Centro Internacional de Agricultura Tropical) in Palmira, Colombia. By integrating datasets from different crops and locations, we developed and evaluated a robust plot quality assessment pipeline capable of generalizing across crop types, field layouts, and environments. The spatial distribution of the study sites, along with representative samples from each dataset, is illustrated in Figure 1, and a summary of the datasets is provided in Table 1.

**Figure 1.**
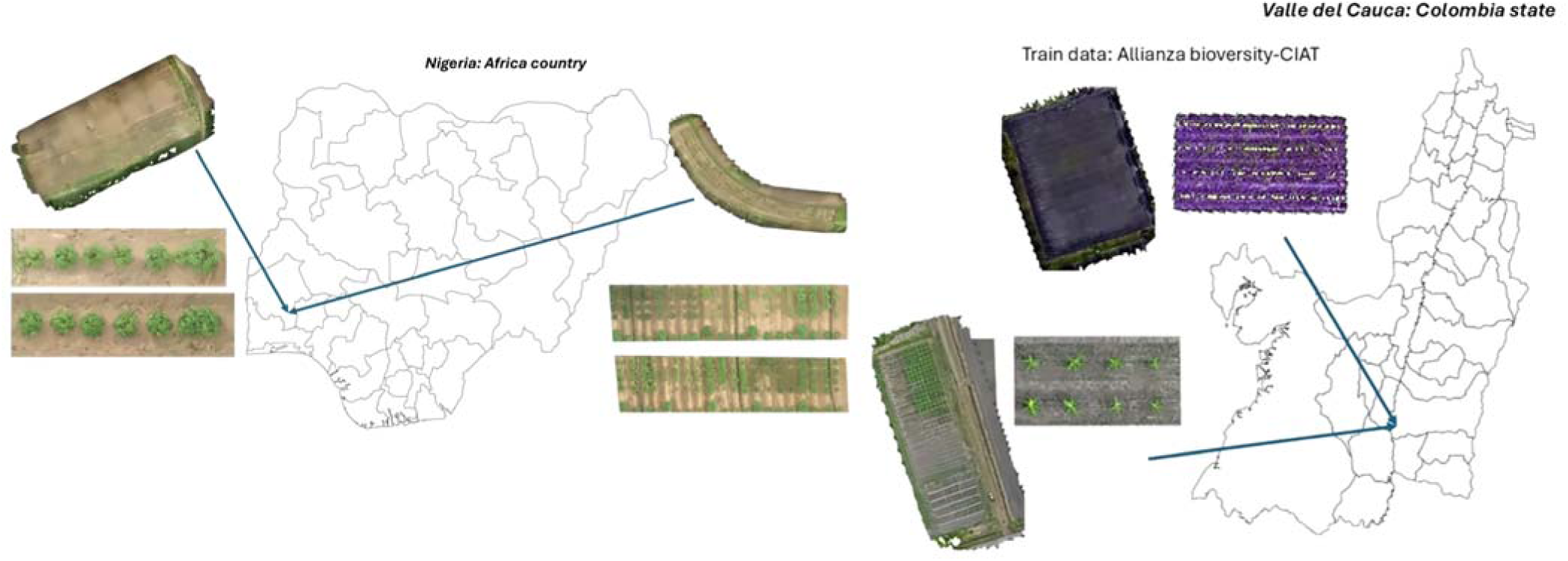
Distribution of dataset sources and image characteristics.

**Table 1.** Study sites and dataset used for cross-crop demonstration.

| **Crop** | **Country** | **Location** | **Trial type** | **UAV platform** | **RGB camera** | **No. of images** |
|---|---|---|---|---|---|---|
| Cassava | Nigeria | Ibadan | Breeding trial | DJI Mavic M3M | RGB | 336 |
| Cassava | Nigeria | Ibadan | Breeding trial |  |  | 120 |
| Banana | Colombia | Palmira | Breeding trial | DJI Matrice 300 | RGB | 56 |
| Common bean | Colombia | Palmira | Breeding trial |  | DJI Zenmuse L1 | 252 |

High-resolution orthomosaics were generated from images acquired with RGB cameras mounted on unmanned aerial vehicles (UAVs) flown over early-stage crop fields. The datasets cover banana, cassava, and common bean during early vegetative development. This is approximately one to two months after planting for the long-duration crops and two to three weeks after planting for common bean, a stage characterized by high sensitivity to soil background and weed interference. For cassava, the model was trained on one trial field at IITA and evaluated on a second, independent trial field at the same station. Because the two fields differ in planting layout, plant development, and background conditions, the evaluation could test the model’s ability to generalize beyond the field it was trained on. For banana, both training and validation data were obtained from breeding trials at CIAT. The banana and common bean datasets from CIAT add further agronomic diversity. They capture the specific spatial distributions, canopy features, and background challenges of each crop at early stages, under soil, climatic, and management conditions that differ from those of the African site. The inclusion of these geographically and agronomically diverse datasets introduces substantial variability in plant morphology, background conditions, and spatial organization. This variability was intentionally incorporated into the experimental design to assess the robustness and generalization capability of the proposed pipeline under real-world conditions. This matters most at early crop stages, where plant detection and characterization are inherently more challenging.

### 2.2 Plot Delineation and Orthomosaic Processing

Individual experimental plots were delineated as vector polygons using a geographic information system software (QGIS), allowing precise alignment with visible crop rows and field structures. This manual delineation approach enables accurate representation of real field conditions, particularly in cases where plot boundaries are irregular or not perfectly aligned. The resulting plot boundaries were stored as shapefiles and used to define the spatial extent of each experimental unit. Given that the data were collected from multiple sources and locations, particular attention was given to ensuring spatial consistency between vector geometries and the corresponding RGB orthomosaics. In practice, inconsistencies in the definition of the coordinate reference system (CRS) may arise during manual processing or data integration.

To address this, an automated CRS validation and harmonization step was incorporated into the processing pipeline. The CRS of each shapefile was systematically compared with that of the orthomosaic, and whenever discrepancies were identified, the vector geometries were reprojected to match the raster CRS prior to any spatial operation. This procedure ensures correct spatial overlap and prevents misalignment issues during plot extraction. Each plot polygon was subsequently used to extract image subsets from the orthomosaic through geometric masking. This operation generates individual plot-level image chips that preserve the original spatial resolution and radiometric properties of the source imagery, while maintaining an exact correspondence between pixel coordinates and geographic location. The use of geospatial masking also ensures that irregular plot geometries are preserved, rather than approximated by rectangular crops, which is particularly important in real agricultural settings. The resulting dataset consists of spatially consistent plot-level images that serve as the foundation for subsequent stages of the pipeline, including plant detection, segmentation, and agronomic metric computation.

### 2.3 Dataset Generation and Annotation

A supervised dataset was constructed from the plot-level image chips obtained in the previous processing step, where each plot was treated as an independent observational unit while preserving its spatial and radiometric integrity. Manual annotation was performed to identify individual plants within each plot across the cassava, banana, and common bean datasets. An interactive annotation interface was developed to facilitate precise bounding box placement directly over the extracted plot images. This approach allowed the annotator to adapt to variations in plant size, morphology, and spatial distribution, which are particularly pronounced during early crop stages and vary significantly among the evaluated crops, including the specific canopy features and clustering of common bean plants. To ensure annotation consistency, a common set of labeling criteria was applied throughout the process. Bounding boxes were defined to enclose the visible canopy of each plant, avoiding excessive background inclusion while remaining robust to partial occlusion or overlapping vegetation. Ambiguous instances, such as very small or visually degraded plants, were annotated conservatively to reduce label noise and improve model stability during training. All annotations were stored in the YOLO format, where each image is associated with a label file containing normalized bounding box coordinates and class identifiers. A single-class configuration was adopted, focusing exclusively on plant detection to simplify the learning objective and maximize detection performance under limited data conditions. The annotated dataset was used to train and compare three YOLO11 variants of increasing capacity, namely nano (YOLO11n), small (YOLO11s), and medium (YOLO11m), within the Ultralytics framework (Jocher & Qiu, 2024), ensuring full compatibility between the annotation structure and the detection pipeline. YOLO11 was selected as the detection architecture based on several technical and practical criteria relevant to UAV-based agricultural phenotyping. Released by Ultralytics in September 2024, YOLO11 introduces improvements in architecture and training methods; its medium variant (YOLO11m) achieves a higher mean average precision (mAP) on the COCO benchmark while using 22% fewer parameters than YOLO8m, making it computationally efficient without compromising accuracy (Sapkota & Karkee, 2026). This efficiency is critical in breeding-scale applications, where large numbers of plot-level image chips must be processed across multiple crops and field conditions. Unlike YOLO10, which is primarily focused on object detection, YOLO11 natively supports instance segmentation, pose estimation, and additional computer vision tasks within a unified architecture, while maintaining low memory requirements during training (Sapkota & Karkee, 2026). In agricultural applications, YOLO11 has been used as the foundation for UAV-based plant detection, where its architecture effectively addresses key challenges such as small object sizes and the complex, heterogeneous backgrounds common in field imagery (Zhou & Zhao, 2025). Its compact CSP-based blocks and lightweight attention modules increase channel interaction without inflating latency, improving feature reuse and yielding better FLOPs-to-mAP ratios on both mainstream GPUs and edge devices (Sapkota & Karkee, 2026). Comparing variants of different sizes made it possible to assess whether additional model capacity translates into better detection performance, given the heterogeneous nature of the multi-crop dataset, the limited size of the annotated dataset, and the need for efficient inference across the large number of experimental plots evaluated in this study. The variant offering the best trade-off between detection accuracy and computational cost was then adopted for the subsequent stages of the pipeline (Section 3.1).

The dataset was partitioned at the plot level, so that all image chips from a given plot were assigned to a single subset, preventing spatial leakage between samples. For cassava, plots from one IITA trial field were randomly partitioned into training and validation subsets, while plots from a second, independent trial field at the same station were reserved as the test set. This field-level separation introduces a distribution shift between training and test data, enabling a more realistic evaluation of model generalization in agricultural environments, where variability across fields is a critical factor. For banana and common bean, plots from the CIAT breeding trials were randomly partitioned into training, validation, and test subsets. Although manual annotation is inherently time-intensive, it provides high-quality ground truth data, which is essential for training reliable object detection models under complex and heterogeneous field conditions. The resulting dataset captures a wide range of variability in plant appearance, background characteristics, and spatial organization, forming a robust foundation for subsequent model development. Representative annotated samples illustrating variability in plant size, background conditions, and the presence of weeds are shown in Figure 2.

**Figure 2.**
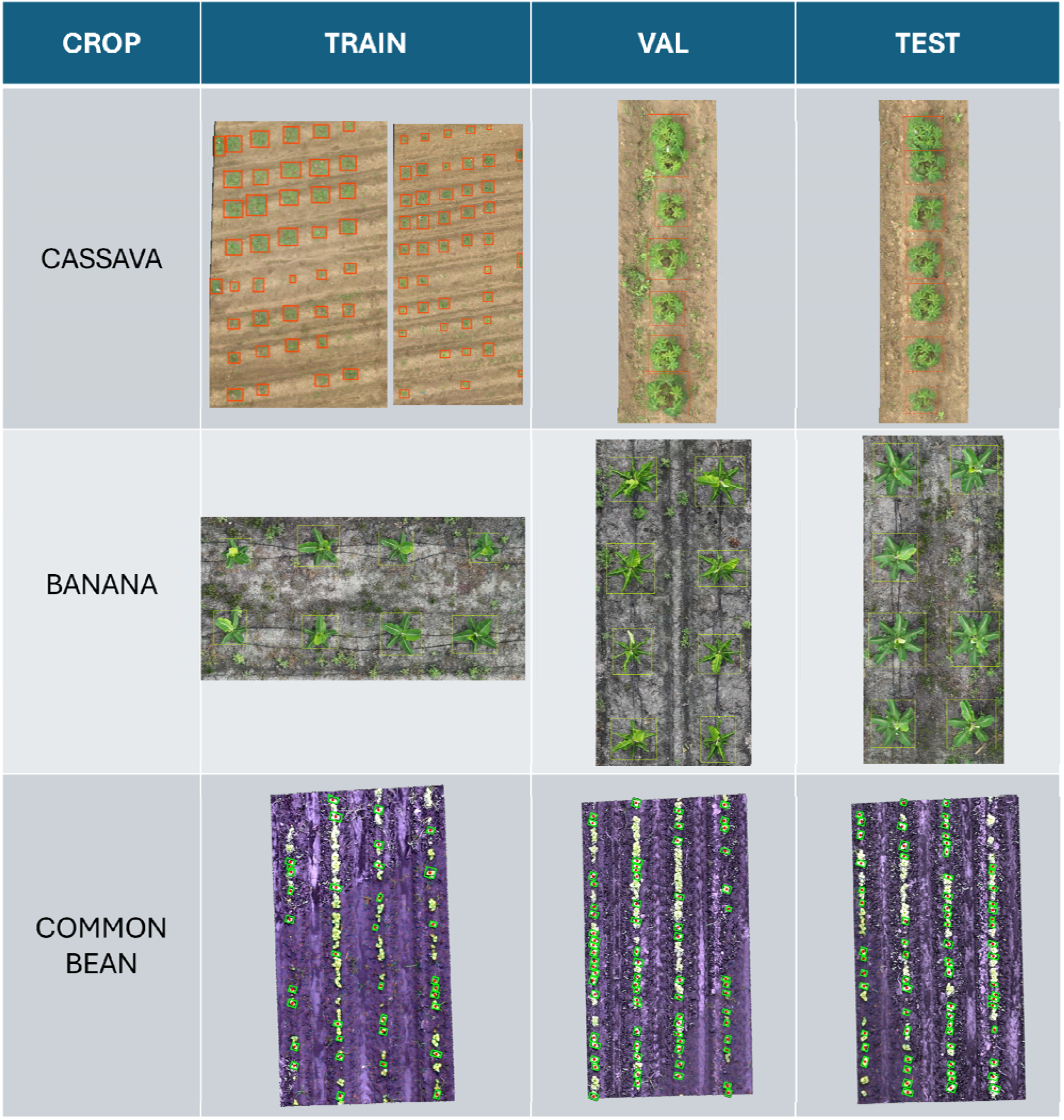
Examples of annotated early season plot-level images showing variability in plant size, canopy structure, and background complexity, including cases with significant weed presence.

### 2.4 Proposed Methodology

The proposed methodology integrates object detection, instance-level segmentation, and vegetation analysis to derive agronomic metrics at the plot level from high-resolution UAV imagery. The pipeline is designed to operate directly on plot-level image chips and produce quantitative indicators related to plant stand, uniformity, weed presence, and crop vigor.

#### 2.4.1 Plant Detection using YOLO

Plant detection was performed using a deep learning-based object detection model based on the YOLO architecture, implemented within the Ultralytics framework. To identify the most suitable model configuration for detecting cassava, banana, and bean crops, different variants of the YOLO11 family (Nano, Small, and Medium) were evaluated under the same training conditions. The experimental results showed that the YOLO11n (Nano) variant achieved comparable performance to larger models, particularly in terms of the stringent mAP@50-95 metric, indicating consistent bounding box localization across the distinct field conditions of all three crops. This behavior is attributed to the relatively simple visual structure of early-stage crops and the limited size of the training dataset, where larger models may lead to overfitting without providing additional performance gains. Based on these findings, YOLO11s was selected as the final model, as it provides an optimal balance between high detection accuracy, generalization capability, and computational efficiency. The model was trained using the annotated dataset described in Section 2.3, where each plant instance—accounting for the distinct morphological traits of cassava, banana, and beans—is represented by a bounding box. Given the limited size of the training dataset and the variability across acquisition conditions, an extensive data augmentation strategy was incorporated during training to improve generalization. This includes geometric transformations such as random rotations and scaling, as well as spatial augmentations such as horizontal and vertical flipping. These transformations enable the model to learn invariance to plant orientation and spatial arrangement.

In addition, advanced augmentation techniques were applied to simulate complex field conditions. Mosaic augmentation was used to combine multiple training images into a single composite sample, allowing the model to learn from diverse spatial contexts and plant distributions, such as the tighter spatial clustering often observed in early-stage bean plots. MixUp augmentation was also employed to blend images, improving robustness to partial occlusions and overlapping vegetation. Photometric augmentations, including variations in hue and saturation, were introduced to account for changes in illumination and sensor response across different flights and locations. This is particularly important in UAV-based imagery, where lighting conditions can vary significantly even within the same field. These augmentation strategies are critical for bridging the domain gap between training and unseen datasets, especially in scenarios involving different soil backgrounds, crop varieties, and growth stages. By exposing the model to a wider range of synthetic variations during training, the detection performance becomes more stable and transferable across heterogeneous agricultural environments. During inference, the model predicts candidate bounding boxes along with confidence scores for each detected plant. To ensure consistency with the expected planting configuration, a top-N filtering strategy was applied, where only the detections with the highest confidence scores were retained up to the expected number of plants per plot. This step reduces false positives and stabilizes plant counting under challenging conditions such as background clutter, weed interference, or partial occlusion. The resulting detections are used to estimate plant count and derive the stand establishment metric, defined as the ratio between detected plants and the expected number of plants per plot.

#### 2.4.2 Plant Segmentation using SAM

To obtain an accurate spatial delineation of individual plants, a prompt-based segmentation strategy was implemented using the Segment Anything Model (SAM). Instead of applying generic image segmentation, the proposed approach leverages object detection outputs as structured priors to guide the segmentation process. Bounding boxes generated by the YOLO detection stage were used as spatial prompts, effectively constraining SAM to operate within regions of interest corresponding to individual plant instances. This guided formulation mitigates the ambiguity typically encountered in agricultural imagery, where heterogeneous backgrounds, including soil, crop residues, and weeds—can lead to over-segmentation or leakage into non-crop regions when using unconstrained segmentation methods. For each bounding box, SAM produces multiple candidate masks along with confidence scores. The mask with the highest confidence was selected as the final representation of the plant instance. The resulting masks were aggregated to generate a binary representation of crop regions at the plot level. Beyond providing instance-level delineation, this segmentation step enables the construction of complementary spatial masks that are critical for downstream analysis. In particular, the plant masks derived from SAM are used to isolate crop pixels from the surrounding scene, allowing the generation of a vegetation mask based on spectral criteria to be partitioned into crop and non-crop components. This distinction is essential for accurately identifying weed presence, as vegetation pixels not associated with detected crop plants are interpreted as weeds.

From a methodological perspective, this approach can be interpreted as a weakly supervised segmentation framework, where high-quality pixel-level annotations are obtained without explicitly training a segmentation model on manually labeled masks. By combining detection-driven localization with foundation model capabilities, the pipeline effectively bridges the gap between object detection and semantic understanding. Furthermore, the integration of SAM enables consistent segmentation performance across varying field conditions and crop types, without requiring retraining or domain-specific fine-tuning. This characteristic is especially valuable in agricultural applications, where data heterogeneity and limited labeled datasets are common constraints.

The generated plant masks therefore serve a dual role: they provide a precise geometric representation of individual plants and enable the separation of crop and non-crop vegetation, forming the basis for subsequent computations such as plant area estimation, intra-plot variability analysis, and weed coverage assessment.

#### 2.4.3 Plant Uniformity Estimation

Plant uniformity was assessed to quantify the spatial consistency of crop development within each plot. Rather than relying solely on plant count, this metric captures intra-plot variability, providing a more comprehensive evaluation of crop establishment quality. Uniformity was estimated based on the distribution of individual plant areas derived from the segmentation stage. For each detected plant, the corresponding mask generated by SAM was used to compute its pixel-level area. These area measurements serve as proxies for plant size and development status at early growth stages.

To quantify variability, the coefficient of variation (CV) was computed as the ratio between the standard deviation and the mean of plant areas within each plot. This normalized metric allows comparison across plots with different absolute plant sizes, making it suitable for heterogeneous field conditions. Lower CV values indicate more uniform plant development, where individuals exhibit similar growth patterns and canopy sizes. In contrast, higher CV values reflect uneven development, which may be associated with factors such as non-uniform germination, localized stress conditions, or variability in soil properties.

The use of segmentation-derived plant areas provides a significant advantage over simpler proxies such as bounding box dimensions, as it captures the true spatial extent of plant canopies. This leads to a more accurate and biologically meaningful estimation of uniformity. From an agronomic perspective, uniformity is a critical indicator of crop performance, particularly during early growth stages. Plots with high uniformity are more likely to achieve optimal resource utilization and yield potential, while high variability may indicate underlying issues that require management intervention.

The resulting uniformity metric was subsequently normalized into a discrete score, enabling its integration into the overall plot quality assessment framework.

#### 2.4.4 Weed Detection and Coverage Estimation

Weed presence was estimated through a hybrid, weakly supervised approach that combines spectral vegetation detection with segmentation-derived crop masks. Instead of directly detecting weeds as an independent class, the problem was reformulated as the separation of vegetation into crop and non-crop components. Initially, vegetation pixels were identified using a dual-threshold strategy based on the Excess Green (ExG) index and HSV color space filtering. The ExG index enhances the green spectral response characteristic of vegetation while suppressing soil and non-vegetative elements, whereas HSV thresholding constrains the detection to chromatic ranges consistent with vegetation under varying illumination conditions. The combination of these complementary representations provides a robust approximation of total vegetation coverage across heterogeneous scenes.

Formally, let *V* denote the set of vegetation pixels obtained from spectral filtering, and *C* as the set of crop pixels derived from the segmentation stage. The weed mask *W* is then defined as the residual set:

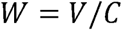

This formulation leverages the structural information provided by instance-level crop segmentation to disambiguate vegetation types, effectively transforming weed detection into a set-theoretic subtraction problem. As a result, weeds are implicitly identified as vegetation not associated with detected crop instances. This approach offers several advantages over conventional supervised weed detection methods. First, it eliminates the need for explicit weed annotations, which are typically scarce and expensive to obtain. Second, it decouples the problem into two more tractable sub-tasks—vegetation detection and crop delineation—each of which can be solved more robustly using existing techniques. Third, it provides adaptability across different crop types and field conditions, as it relies on general vegetation properties rather than species-specific features.

To improve the spatial coherence of the weed mask and reduce noise introduced by small artifacts or misclassified pixels, morphological filtering was applied as a post-processing step. This operation removes isolated regions and enforces local consistency, which is particularly important in early-stage imagery where vegetation signals may be weak or fragmented. Weed coverage was quantified as the ratio between the number of weed pixels and the total number of pixels within the plot area, yielding a normalized measure of weed pressure:

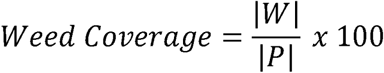

where *PP* denotes the set of all pixels in the plot. This normalization ensures comparability across plots of different sizes and resolutions. From an agronomic perspective, weed coverage serves as a proxy for interspecific competition during early crop development. High weed presence can significantly impact resource availability, affecting crop establishment and subsequent yield potential. By integrating spectral and structural information, the proposed method provides a reliable and scalable estimation of weed pressure without requiring additional labeled data.

#### 2.4.5 Crop Greenness Estimation

Crop vigor was assessed through the estimation of canopy greenness using the Visible Atmospherically Resistant Index (VARI). This index is specifically designed for RGB imagery and provides a robust approximation of vegetation conditions under varying illumination conditions. VARI was computed for each pixel using the normalized relationship between the green and red channels, reducing sensitivity to lighting variability and atmospheric effects. Compared to raw spectral values, this formulation enhances the contrast between healthy vegetation and background elements such as soil or residues.

To ensure that the greenness metric reflects only crop conditions, the computation was restricted exclusively to pixels corresponding to segmented plant regions obtained from the SAM stage. By masking out non-crop areas, including soil and weeds, the analysis focuses solely on the physiological state of the target plants. This selective computation represents a key methodological step, as it avoids contamination from background variability, which is particularly significant in early-stage agricultural imagery where soil exposure is high. As a result, the estimated greenness values more accurately reflect plant health rather than scene composition.

For each plot, the mean VARI value was calculated across all plant pixels, providing a single representative indicator of crop vigor. Higher VARI values are associated with increased chlorophyll content and healthier vegetation, while lower values may indicate stress, poor establishment, or suboptimal growth conditions. From an agronomic perspective, this metric complements structural indicators such as plant count and uniformity by incorporating physiological information. While detection and segmentation capture the presence and spatial distribution of plants, VARI provides insight into their condition, enabling a more comprehensive assessment of plot performance. The resulting greenness values were subsequently mapped into discrete scores, allowing their integration into the overall plot quality framework.

**Table 2.** UAV image acquisition and orthomosaic-generation parameters.

| **Parameter** | **Value** |
|---|---|
| UAV platform | DJI M3M |
| Camera | DJI M3M |
| Flight altitude (m above ground level) | 20.5 |
| Ground sampling distance (cm pixel□<sup>1</sup>) | 0.547 |
| Forward overlap (%) | 84% |
| Side overlap (%) | 80% |
| Flight speed (m s<sup>−1</sup>) | 4 m s<sup>-1</sup> |
| Image acquisition growth stage | 2–3 months after planting |
| Orthomosaic processing software | Agisoft Metashape Professional |
| Final orthomosaic resolution | 5.47 mm/pixel |

#### 2.4.6 Plot Quality Scoring

To provide a comprehensive assessment of crop performance at the plot level, a composite scoring framework was developed by integrating the structural and physiological metrics derived in the previous stages. This formulation enables the transformation of heterogeneous visual information into a single, interpretable indicator of plot quality. Four complementary components were considered: plant stand establishment, plant uniformity, weed coverage, and crop greenness. Each of these metrics captures a distinct aspect of crop condition. Stand establishment reflects plant presence relative to the expected planting configuration, uniformity quantifies intra-plot variability, weed coverage estimates competitive pressure, and greenness provides an indicator of plant physiological status.

To enable integration, each component was first mapped into a discrete score based on agronomically meaningful thresholds. This normalization step ensures comparability between metrics with different scales and distributions, while preserving their interpretability in practical decision-making contexts. The Plot Quality Index (PQI) was computed as a weighted combination of these normalized components:

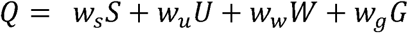

where *SS, UU WW*, and *GG* represent the scores corresponding to stand, uniformity, weed coverage, and greenness, respectively, and *w_i_w_i_* are their associated weights. Each component was mapped onto a discrete 1–5 score, and the weights were set to *w_s_* = 0.35, *w_u_* = 0.25, *w_w_* = 0.2 and *w_g_* = 0.2, reflecting the greater agronomic importance of stand establishment and uniformity during early crop development. The threshold ranges applied to each metric are given in Table 3. This weighted formulation allows flexible adaptation to different agronomic priorities while maintaining a consistent evaluation framework. In the present study, the selected weights prioritize structural establishment metrics, which are critical during early growth stages, while still incorporating environmental and physiological indicators.

**Table 3.** Threshold values used to convert each plot-level metric — stand establishment, coefficient of variation (CV) of plant area, weed coverage and mean VARI — into a discrete 1–5 component score. Components that cannot be computed for a plot (no detected plants) are assigned a score of 0.

| **Score** | **Stand (%)** | **CV of plant area (%)** | **Weed cover (%)** | **Mean VARI** |
|---|---|---|---|---|
| 5 | >95 | <15 | <5 | >0.25 |
| 4 | 85–95 | 15–<25 | 5–10 | >0.15–0.25 |
| 3 | 70–<85 | 25–<40 | >10–20 | >0.08–0.15 |
| 2 | 50–<70 | 40–<60 | >20–40 | >0.03–0.08 |
| 1 | <50 | ≥60 | >40 | ≤0.03 |

**Table 4.**
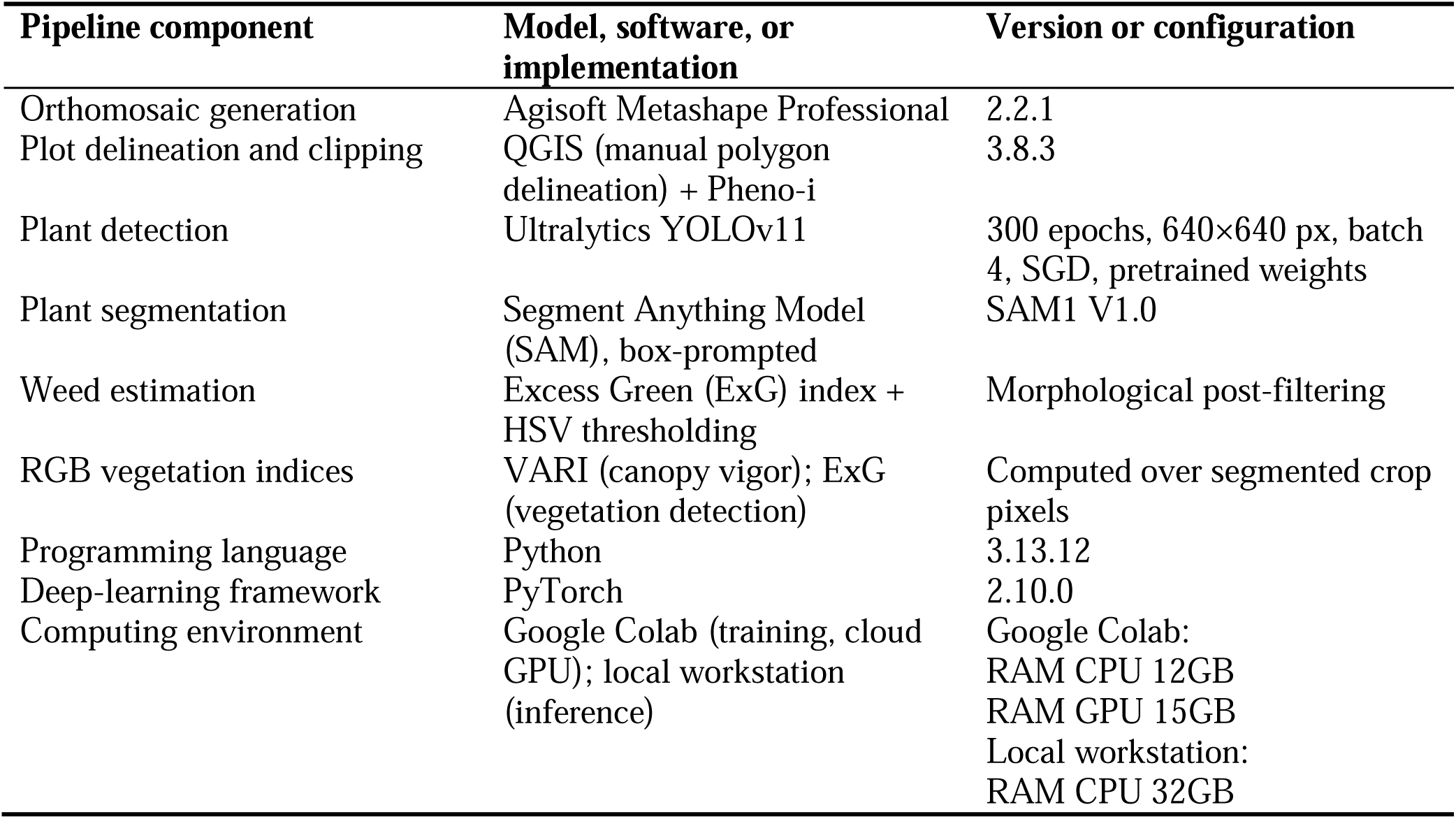
Software, models, and implementation environment used in the processing pipeline.

| **Pipeline component** | **Model, software, or implementation** | **Version or configuration** |
|---|---|---|
| Orthomosaic generation | Agisoft Metashape Professional | 2.2.1 |
| Plot delineation and clipping | QGIS (manual polygon delineation) + Pheno-i | 3.8.3 |
| Plant detection | Ultralytics YOLOv11 | 300 epochs, 640×640 px, batch 4, SGD, pretrained weights |
| Plant segmentation | Segment Anything Model (SAM), box-prompted | SAM1 V1.0 |
| Weed estimation | Excess Green (ExG) index + HSV thresholding | Morphological post-filtering |
| RGB vegetation indices | VARI (canopy vigor); ExG (vegetation detection) | Computed over segmented crop pixels |
| Programming language | Python | 3.13.12 |
| Deep-learning framework | PyTorch | 2.10.0 |
| Computing environment | Google Colab (training, cloud GPU); local workstation (inference) | Google Colab:<br>RAM CPU 12GB<br>RAM GPU 15GB<br>Local workstation:<br>RAM CPU 32GB |

To facilitate interpretation, the resulting score, which ranges from 1 to 5, was rescaled to a percentage as PQI (%) = (Q − 1)/4 × 100 and mapped into four qualitative categories: Poor (< 40%), Moderate (40–60%), Good (60–80%) and Excellent (≥ 80%). This categorical representation enables straightforward integration into decision-making workflows, allowing practitioners to rapidly identify plots requiring intervention. From a methodological perspective, this scoring system represents a key contribution of the proposed pipeline. Rather than relying on isolated metrics, it provides a unified framework that integrates multiple sources of information into a single agronomically meaningful indicator. This approach bridges the gap between computer vision outputs and actionable insights, enabling scalable and interpretable crop monitoring using UAV imagery.

#### 2.4.7 Training Configuration and Experimental Setup

The performance of the detection model was evaluated using standard object detection metrics, including precision, recall, and mean Average precision (mAP). Precision measures the proportion of correctly predicted bounding boxes relative to the total number of predicted boxes, while Recall quantifies the proportion of correctly detected objects relative to the total number of ground truth instances.

The average precision (AP) Metric is computed from the Precision-Recall curve, summarizing the trade-off between precision and recall across different confidence thresholds. The mAP@50 metric corresponds to the mean AP across classes at an intersection over the union (IoU) threshold of 0.5, while mAP@50-95 represents the average AP across multiple IoU ranging from 0.5 to 0.95, proving a more comprehensive evaluation of localization accuracy.

The definition of the metrics are as follows:

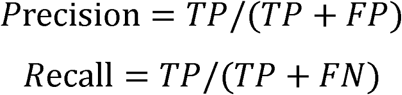

Where TP (true positives) is the number of plants that were correctly detected, FP (false positives) is the number of detections that do not correspond to an actual plant (e.g., weeds, soil or duplicated detections), and FN (false negatives) is the number of actual plants that were not detected by the model. A detection was considered correct (TP) when its Intersection over Union (IoU) with a ground-truth bounding box was equal to or greater than 0.5. Precision therefore measures the proportion of detections that correspond to real plants, whereas recall measures the proportion of real plants that were successfully detected.

Model training was conducted using Google Colab environment, leveraging cloud-based GPU acceleration through the pytorch framework. The model was trained using Ultralytics YOLO11s implementation, initialized from pretrained weights. Training was performed for 300 epochs with an input image resolution of 640 x 640 pixels and a batch size of 4, selected to balance memory constraints and model convergence. Stochastic gradient descent (SGD) was used as the optimization algorithm with default hyperparameters provided by the framework.

A comprehensive data augmentation strategy was applied during training, including Mosaic (1.0), MixUp (0.2), random rotations up to 45°, horizontal and vertical flipping, as well as photometric transformations such as hue and saturation adjustments and scale variations up to 50%. These settings were designed to improve robustness to variability in plant size, orientation, and illumination conditions

All subsequent processing, including model inference and plot-level analysis, was performed locally using a python-based environment.

## 3 RESULTS

### 3.1 Plant Detection Performance

The performance of the plant detection stage was evaluated separately for the banana, cassava, and common bean datasets using three variants of the YOLO11 architecture: nano (YOLO11n), small (YOLO11s), and medium (YOLO11m). This crop-specific approach accounts for differences in plant morphology, spatial arrangement, and background variability among crops. Table 5 summarizes the performance of the evaluated models on the test set of each crop using standard object detection metrics, including precision (P), recall (R), and mean average precision (mAP) at an Intersection over Union (IoU) threshold of 0.5 (mAP@0.5) and averaged over IoU thresholds from 0.5 to 0.95 (mAP@0.5:0.95).

**Table 5.** Detection performance of YOLO models for banana, cassava and common bean datasets.

| **YOLO model** | **Crop Model** | **P(%)** | **R(%)** | **mAP@0.5/%** | **mAP@0.5:0.95/%** |
|---|---|---|---|---|---|
| YOLO11n | Banana | 99.6 | 97.8 | 98.0 | 75.8 |
|  | Cassava | 94.5 | 92.6 | 95.2 | 73.4 |
|  | Bean | 65.2 | 76.1 | 74.8 | 34.5 |
| YOLO11s | Banana | 98.9 | 96.4 | 97.9 | 75.8 |
|  | Cassava | 94.9 | 92.6 | 96.5 | 74.9 |
|  | Bean | 72.0 | 80.0 | 83.7 | 40.5 |
| YOLO11m | Banana | 99.3 | 97.8 | 98.9 | 76.5 |
|  | Cassava | 92.2 | 96.7 | 96.7 | 72.7 |
|  | Bean | 70.5 | 74.6 | 74.9 | 28.8 |

For the banana dataset, all models achieved very high and nearly identical performance, with precision above 98.9%, recall above 96.4%, and mAP@0.5 between 97.9% and 98.9%. Differences at stricter localization thresholds were also marginal: YOLO11m obtained the highest mAP@0.5:0.95 (76.5%), only 0.7 percentage points above YOLO11n and YOLO11s (75.8%). For the cassava dataset, performance remained high across all variants, with mAP@0.5 values between 95.2% and 96.7%. YOLO11s achieved the highest mAP@0.5:0.95 (74.9%), followed by YOLO11n (73.4%) and YOLO11m (72.7%). Although YOLO11m reached the highest recall (96.7%), it also showed the lowest precision (92.2%) and the lowest mAP@0.5:0.95, indicating that its additional detections did not translate into more accurate localization. The common bean dataset presented a considerably more complex detection challenge due to the smaller leaf morphology, tighter spatial clustering of plants, and greater visual interference from exposed soil and weeds. Under these conditions, all metrics decreased substantially and the differences between variants became more pronounced. YOLO11s achieved the best performance across all metrics (P = 72.0%, R = 80.0%, mAP@0.5 = 83.7%, mAP@0.5:0.95 = 40.5%). It outperformed YOLO11n by 8.9 and 6.0 percentage points in mAP@0.5 and mAP@0.5:0.95, respectively, and YOLO11m by 8.8 and 11.7 percentage points. Across the three crops, YOLO11m did not provide performance gains that would justify its higher computational cost, and it obtained the lowest mAP@0.5:0.95 for both cassava and common bean.

These results indicate that increasing model capacity does not necessarily lead to improved detection performance for early-stage crop monitoring. For banana and cassava, the lightweight YOLO11n and YOLO11s variants performed on par with the larger model, with differences of at most 2.2 percentage points in any mAP metric. Only for the more challenging common bean dataset did the moderate increase in capacity from YOLO11n to YOLO11s yield a clear improvement, whereas further scaling to YOLO11m degraded performance. This behavior is consistent with the relatively simple visual structure of early-stage plants and the limited size of the training dataset, under which larger models are more prone to overfitting without capturing additional meaningful features. The high mAP@0.5 values obtained for banana and cassava confirm that the models are highly effective at detecting plant presence, which is essential for tasks such as plant counting and stand estimation. The lower mAP@0.5:0.95 values reflect the inherent difficulty of achieving precise bounding box alignment under stricter IoU thresholds, particularly in early growth stages where plant boundaries are poorly defined and irregular. This effect was most pronounced for common bean, where the gap between mAP@0.5 and mAP@0.5:0.95 exceeded 40 percentage points for all variants, compared with 21–24 percentage points for banana and cassava. Based on these results, YOLO11s was adopted as the detection model for the subsequent stages of the pipeline, as it provided the best overall trade-off between detection accuracy and computational cost, achieving the highest performance on the most challenging crop while remaining a lightweight architecture.

The proposed framework is explicitly designed for early-stage crop conditions, where individual plants remain visually separable and instance-level analysis is feasible. At later growth stages, increased canopy expansion and plant overlap would significantly degrade detection performance, introducing ambiguity in object separation and reducing the reliability of instance-based metrics. To address the limitations of bounding box localization, the pipeline integrates a segmentation stage based on SAM, which refines plant regions beyond coarse detections. In this context, the detection module serves primarily as an instance localization mechanism, while precise spatial characterization is handled in subsequent processing stages. Overall, the results demonstrate that the selected detector (YOLO11s) provides robust performance for banana and cassava and functionally adequate performance for common bean, where the lower localization accuracy further underscores the role of the subsequent segmentation stage in downstream agronomic analysis.

### 3.2 Robustness Across Field Conditions

The robustness of the proposed detection models was assessed by analyzing their behavior under varying field conditions across all three evaluated crops. This evaluation focuses on the ability of the models to generalize beyond the specific conditions under which they were trained. For cassava, robustness was explicitly evaluated through cross-field testing (Figure 3). The model was trained on plots from one IITA breeding trial field (Figure 3a) and applied to plots from a second, independent field at the same station (Figure 3b). The two fields differ markedly in plot layout and background conditions. The training field consists of single-row plots with well-spaced plants over relatively uniform bare soil. The test field, in contrast, comprises multi-row plots with drip irrigation lines, higher weed pressure, and greater heterogeneity in plant size and development. Despite this distribution shift, the model consistently detected the established cassava plants in the test field, maintaining the detection performance reported in Table 5. Most errors were associated with very small or recently emerged plants, which are visually similar to surrounding weeds, and with plants partially cut at plot boundaries, where duplicate or overlapping detections occasionally occurred.

**Figure 3.**
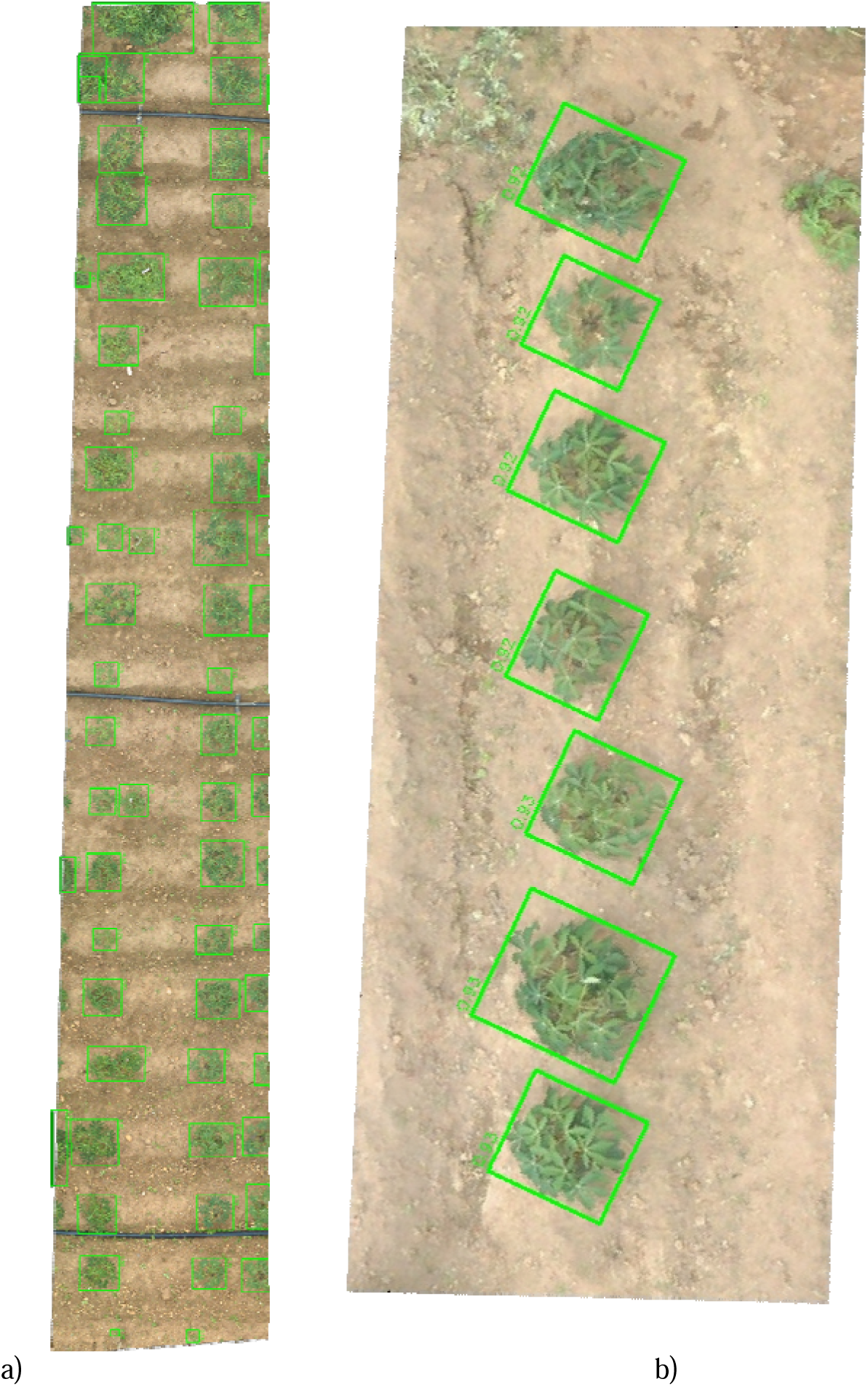
Cross-field detection for cassava at IITA (Ibadan, Nigeria). Detection results obtained with the cassava model a) on a plot from the training field and b) on a plot from an independent test field with a different plot layout, drip irrigation lines, and higher weed presence.

**Table 6.** Summary of segmentation-derived structural metrics.

| Crop | Plant Stand (%) | Mean Plant Area (cm<sup>2</sup>) | Canopy Cover (%) | CV Area (%) |
|---|---|---|---|---|
| Banana | 99.11 ± 0.63 | 5204.37 ± 441.67 | 7.75 ± 0.67 | 35.13 ± 3.10 |
| Cassava | 94.93 ± 0.56 | 2761.33 ± 55.89 | 15.18 ± 0.29 | 41.38 ± 0.97 |
| Common Bean | 77.18 ± 0.97 | 57.92 ± 0.38 | 5.09 ± 0.07 | 30.49 ± 0.18 |

**Table 7.** Summary of weed detection results.

| **Crop** | **Mean Weed Coverage (%)** | **Minimum (%)** | **Maximum (%)** |
|---|---|---|---|
| Banana - CIAT | 8.58 ± 1.16 | 1.85 | 43.95 |
| Cassava - IITA | 1.43 ± 0.07 | 0.02 | 7.55 |
| Bean - CIAT | 7.51 ± 0.43 | 1.04 | 42.15 |

In the case of banana, robustness was evaluated through variability within the dataset. As shown in Figure 4, the model maintains consistent detection behavior across plots with notable differences in soil appearance, lighting conditions, and plant development, suggesting resilience to local environmental changes. For the common bean dataset collected at CIAT, the model was able to localize individual plants despite the specific challenges of this crop (Figure 5), including tighter spatial clustering, smaller canopy sizes, and high visual interference from heterogeneous soil backgrounds and early emerging weeds. However, as reflected in the lower precision and mAP@0.5:0.95 values reported in Table 5, these conditions remain the most challenging for the detector, particularly in separating adjacent plants and achieving precise bounding box alignment.

**Figure 4.**
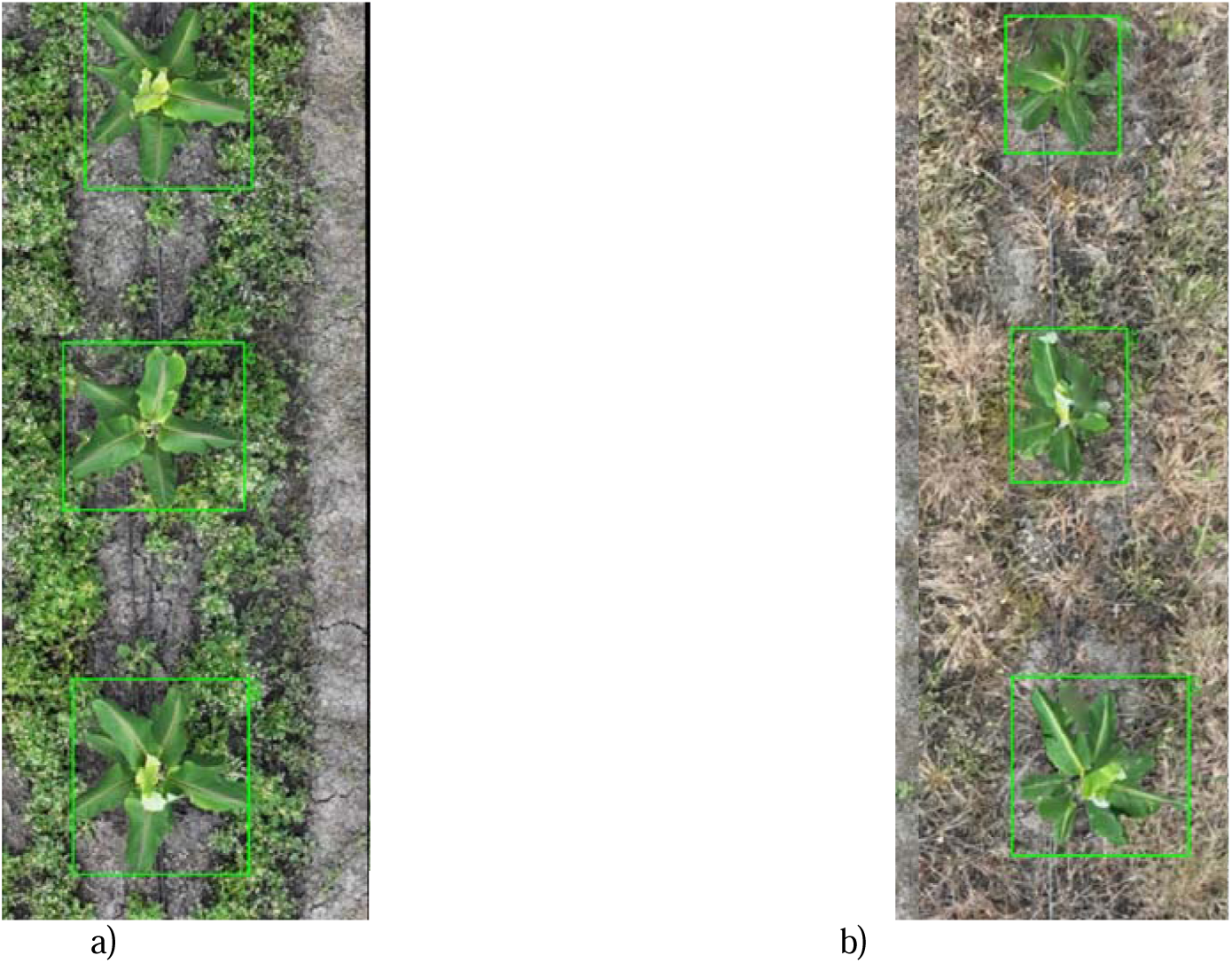
Detection results for banana under varying field conditions at CIAT (Palmira, Colombia). Representative outputs of the YOLO11s banana model on plots differing in soil appearance, lighting conditions, and early-stage plant development. Panels a) and b) show consistent localization of individual plants despite heterogeneous background conditions.

**Figure 5.**
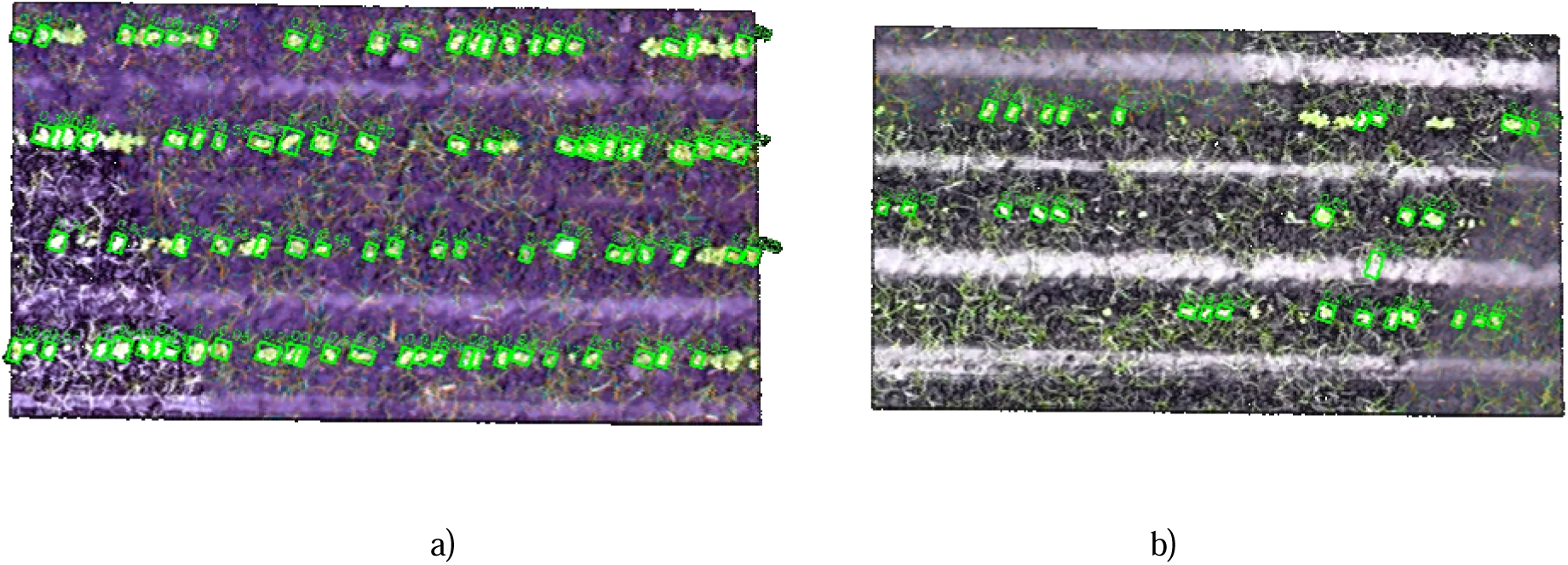
Detection for common beans under varying field conditions. Representative detection results for bean across different plots exhibiting variability in soil texture and early-stage crop development. Panels a) and b) show consistent localization of individual plants despite heterogeneous background conditions.

### 3.3 Plot-Level Agronomic Metrics Evaluation

The proposed integrated framework centers on plot quality as the primary agronomic outcome of this study and characterizes it through a set of complementary indicators of crop establishment and early growth. Plot quality is represented by four key components: crop structure, vegetation vigor, spatial uniformity, and weed infestation. These components are derived from UAV RGB imagery through the integration of object detection, image segmentation, and spectral analysis, and are subsequently combined into a Plot Quality Index (PQI). The PQI provides a single quantitative and interpretable measure of overall plot condition, translating multiple image-derived traits into an agronomically meaningful assessment of early-stage field performance.

#### 3.3.1 Crop Segmentation and Structural Metrics

Following automated plant detection, the Segment Anything Model (SAM) was applied to generate pixel-level masks for each detected plant. The segmentation successfully delineated crop canopies from the surrounding soil background, enabling extraction of structural characteristics that cannot be obtained through object detection alone. Representative segmentation outputs are shown in Figure 6, Figure 7 and Figure 8, where the workflow progresses from the original RGB image to YOLO detections and finally to SAM-generated crop masks.

**Figure 6.**
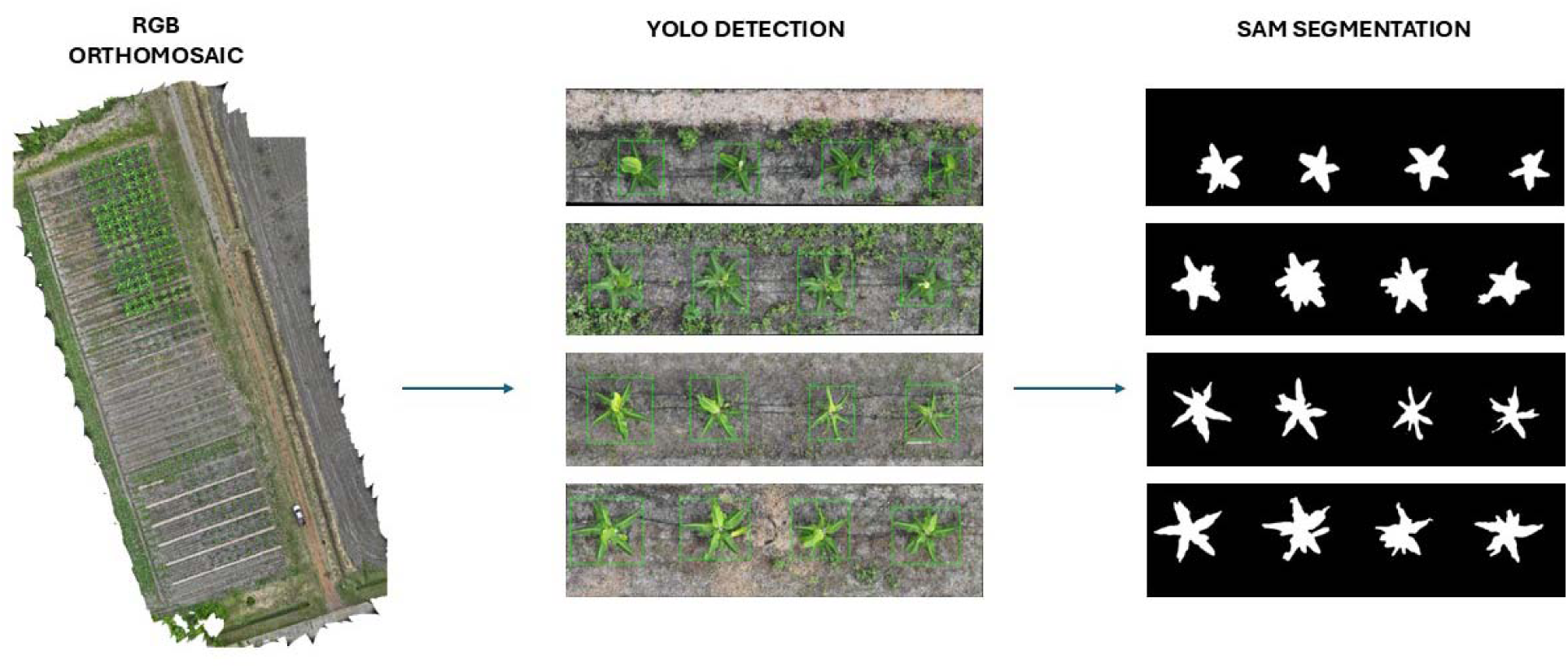
Representative crop segmentation workflow for banana crops.

**Figure 7.**
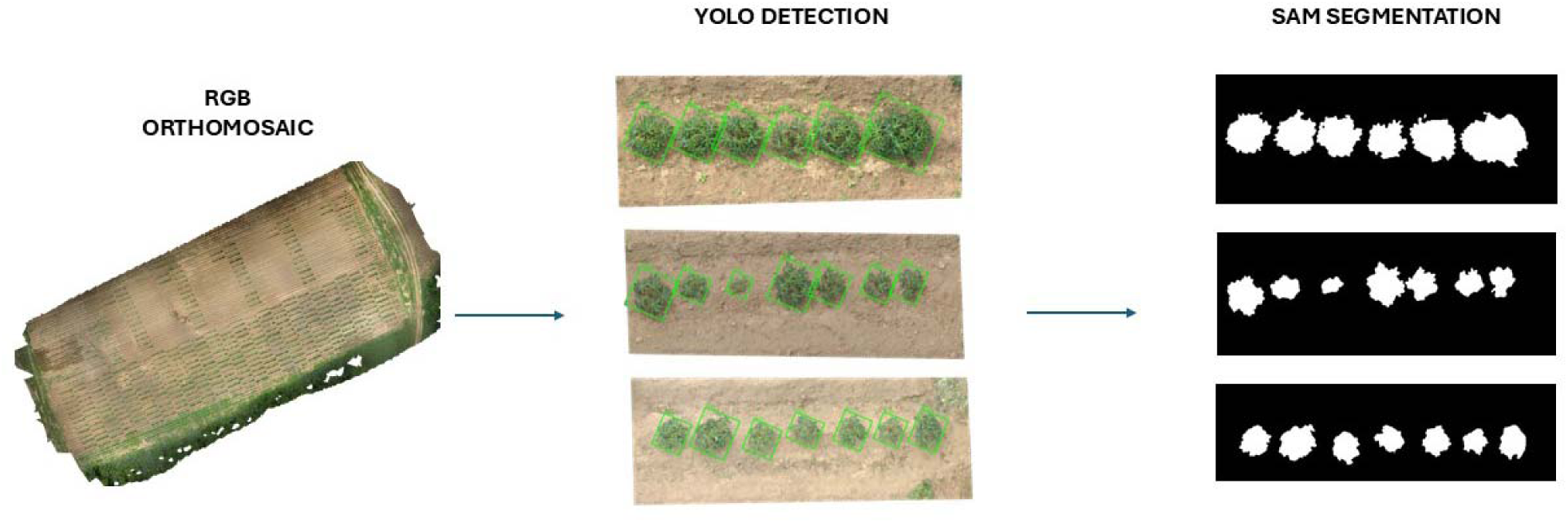
Representative crop segmentation workflow for cassava crops.

**Figure 8.**
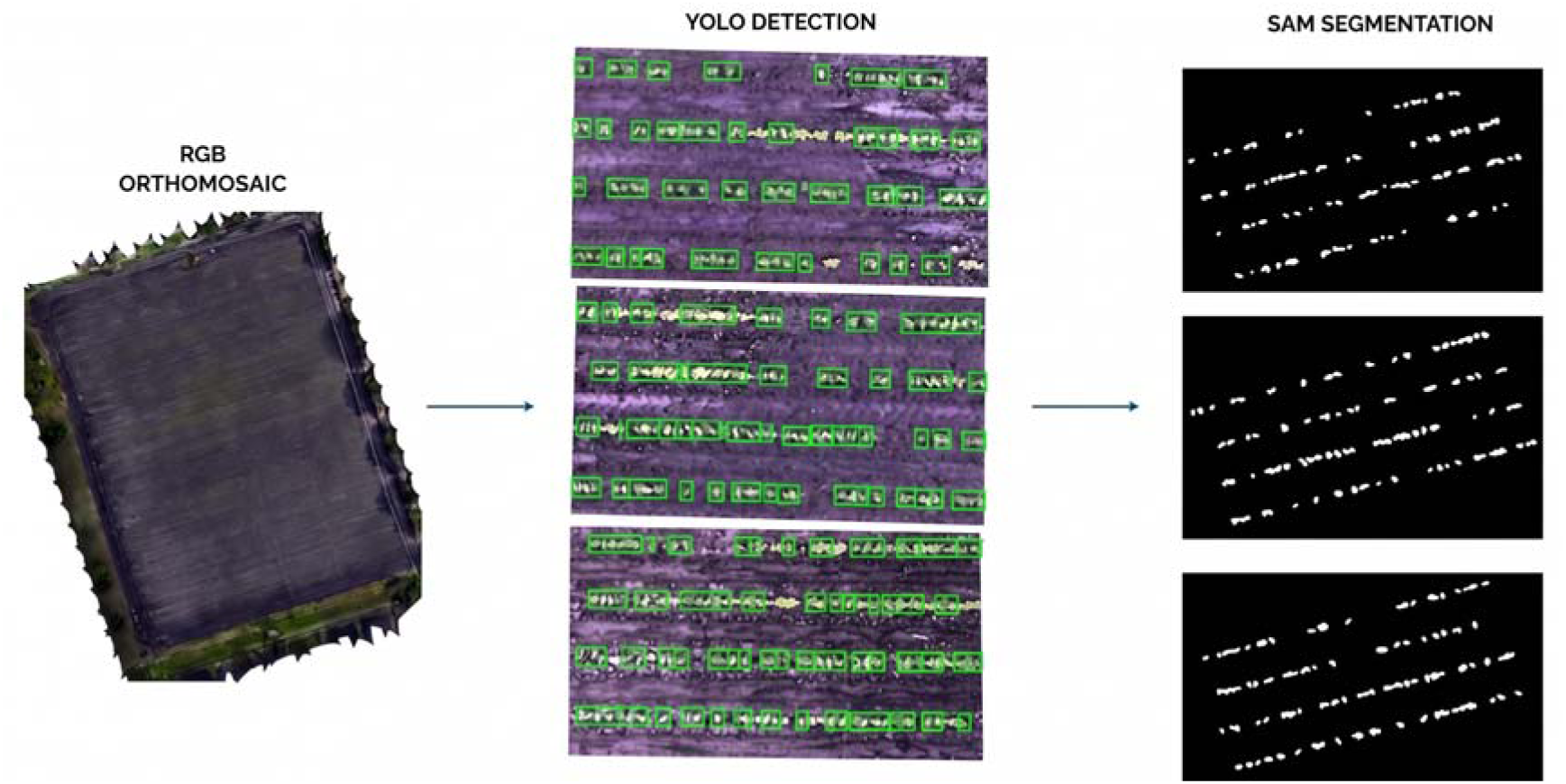
Representative crop segmentation workflow for common bean.

The segmented crop masks enabled estimation of canopy cover, individual plant area, and within-plot spatial variability. Plant stand was calculated as the ratio of detected plants to the expected plant population for each plot, providing a direct measure of establishment success. Spatial uniformity was quantified using the coefficient of variation (CV) of individual plant area, where low CV values indicated uniform crop establishment and higher values reflected heterogeneous emergence and plant development. These segmentation-derived metrics formed the structural basis for subsequent plot quality evaluation.

#### 3.3.2 Weed Detection

The segmentation masks were subsequently used to distinguish crop vegetation from surrounding non-crop vegetation. After excluding segmented crop pixels, the remaining vegetated pixels were classified as weeds using RGB-based vegetation filtering. This procedure enabled automated estimation of weed coverage within each plot while minimizing interference from crop canopies.

Representative weed maps are presented in Figure 9, Figure 10 and Figure 11, illustrating the ability of the framework to identify varying levels of weed infestation across experimental plots. Weed coverage varied considerably among plots and provided complementary information to plant stand and spatial uniformity. In several cases, plots with satisfactory plant populations exhibited reduced PQI values because of increased weed pressure, demonstrating the importance of including weed estimation within the overall assessment framework.

**Figure 9.**
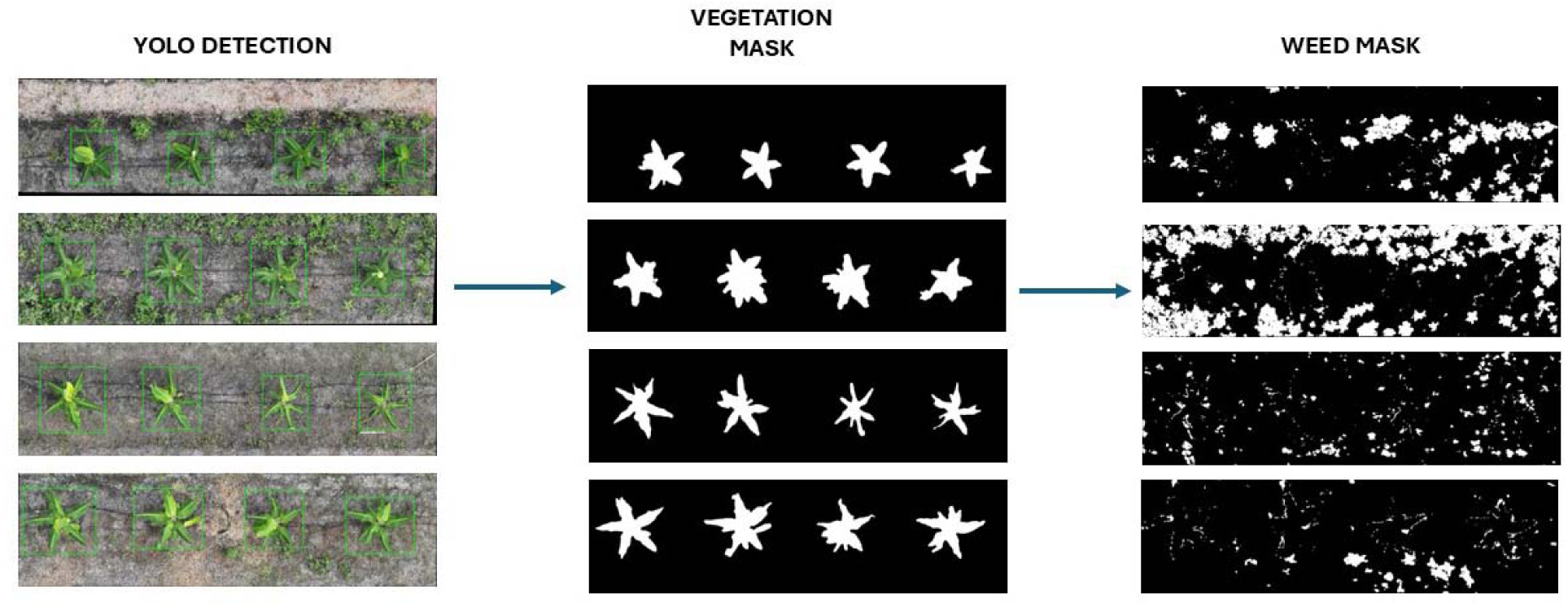
Representative weed detection maps in banana crops

**Figure 10.**
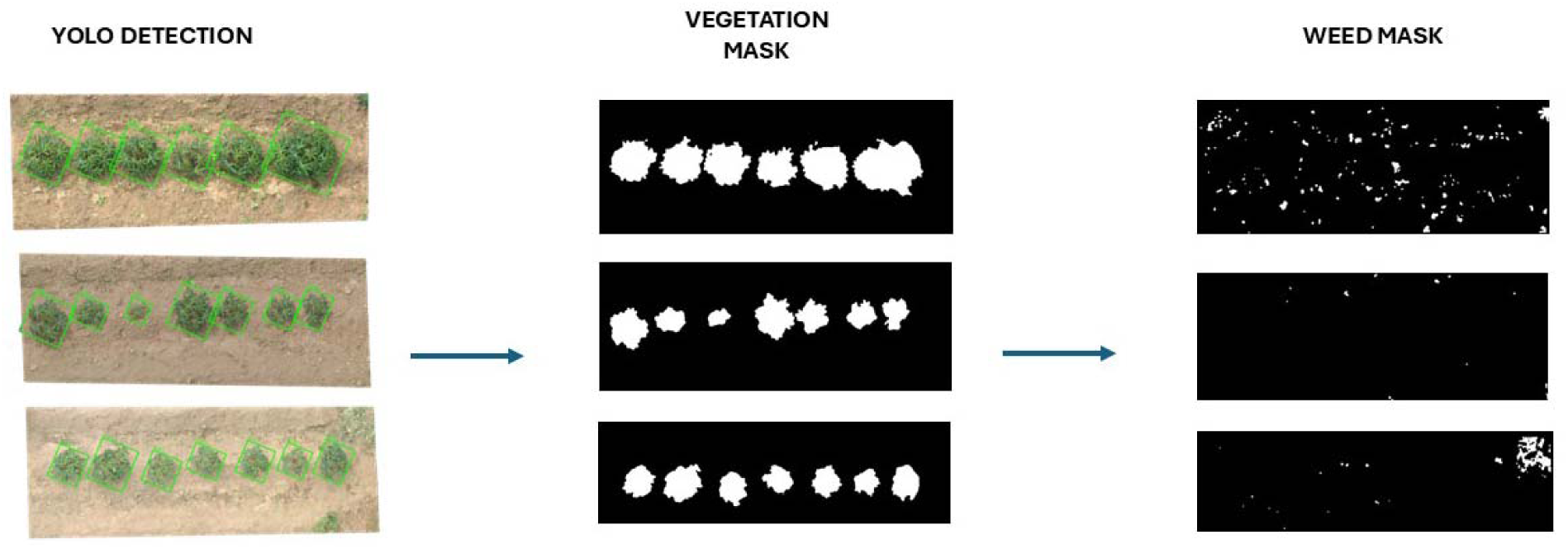
Representatives weed detection maps in cassava crops.

**Figure 11.**
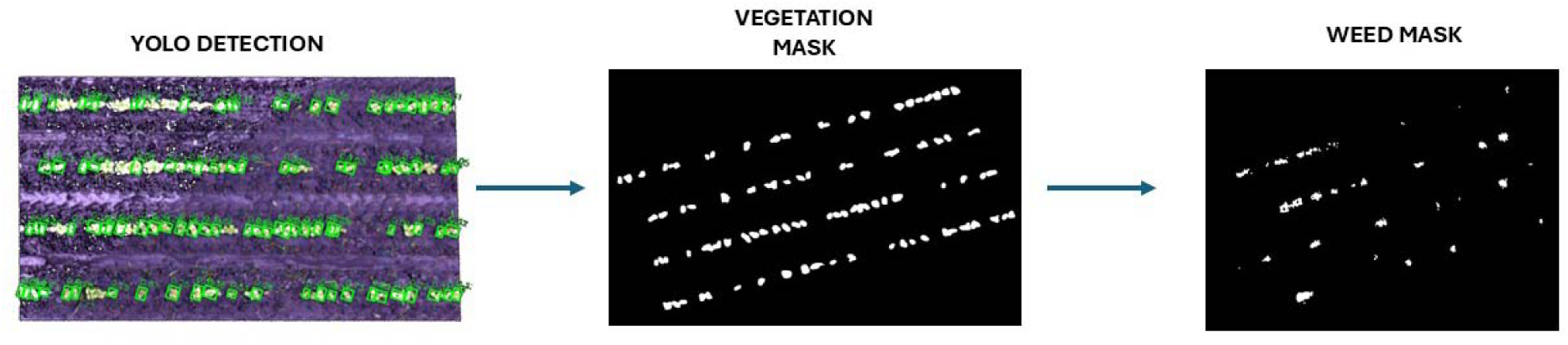
Representative weed detection maps in common beans crops.

#### 3.3.3 RGB Vegetation Index (VARI)

Crop vigor was assessed using the RGB-based Visible Atmospherically Resistant Index (VARI) as a proxy, calculated exclusively from segmented crop pixels to reduce the influence of soil background and weed vegetation. By restricting spectral analysis to crop regions, the framework provided a more representative estimate of canopy greenness during early vegetative growth.

The extracted VARI values reflected differences in canopy development among plots and complemented the structural metrics derived from plant detection and segmentation. Plots with vigorous and uniformly established canopies generally exhibited higher VARI values, whereas plots affected by poor establishment or limited canopy development produced comparatively lower values. These results demonstrate the capability of RGB imagery to quantify crop vigor without requiring multispectral sensors.

The VARI values derived from segmented crop pixels are summarized in Table 8, and their plot-level distributions are shown in Figure 12. Within each dataset, VARI captured plot-to-plot variability in canopy vigor. Banana at CIAT exhibited the highest mean VARI (0.261 ± 0.064), with most plots concentrated in the upper part of the distribution (median 0.278) and a long lower tail extending to 0.025, indicating a small number of plots with markedly reduced canopy development relative to the rest of the trial. For cassava, VARI was computed for the plots of the independent IITA test field, yielding a mean of 0.149 ± 0.034 and a range of 0.050 to 0.244, with an approximately symmetric distribution around the mean and no plots showing near-zero or negative values. Common bean at CIAT displayed a mean VARI of 0.108 ± 0.029 and a range of 0.054 to 0.207, with a slight skew toward higher values. Relative to their means, the three datasets showed comparable plot-to-plot variability, with coefficients of variation of 24.4% for banana, 22.7% for cassava, and 27.3% for common bean, the latter reflecting the slightly greater heterogeneity in early establishment among bean plots. Because VARI is derived from RGB reflectance, it is sensitive to acquisition conditions, including the camera, illumination, and orthomosaic processing. Since the datasets were acquired at different sites, with different UAV platforms and cameras, and at different phenological stages, absolute VARI values are not directly comparable across crops. The higher values observed for banana, for instance, cannot be interpreted as greater vigor relative to cassava or common bean. Accordingly, the index should be interpreted through its plot-level distribution within each dataset, where it supports the relative ranking of plots by canopy vigor rather than the comparison of absolute magnitudes.

**Figure 12.**
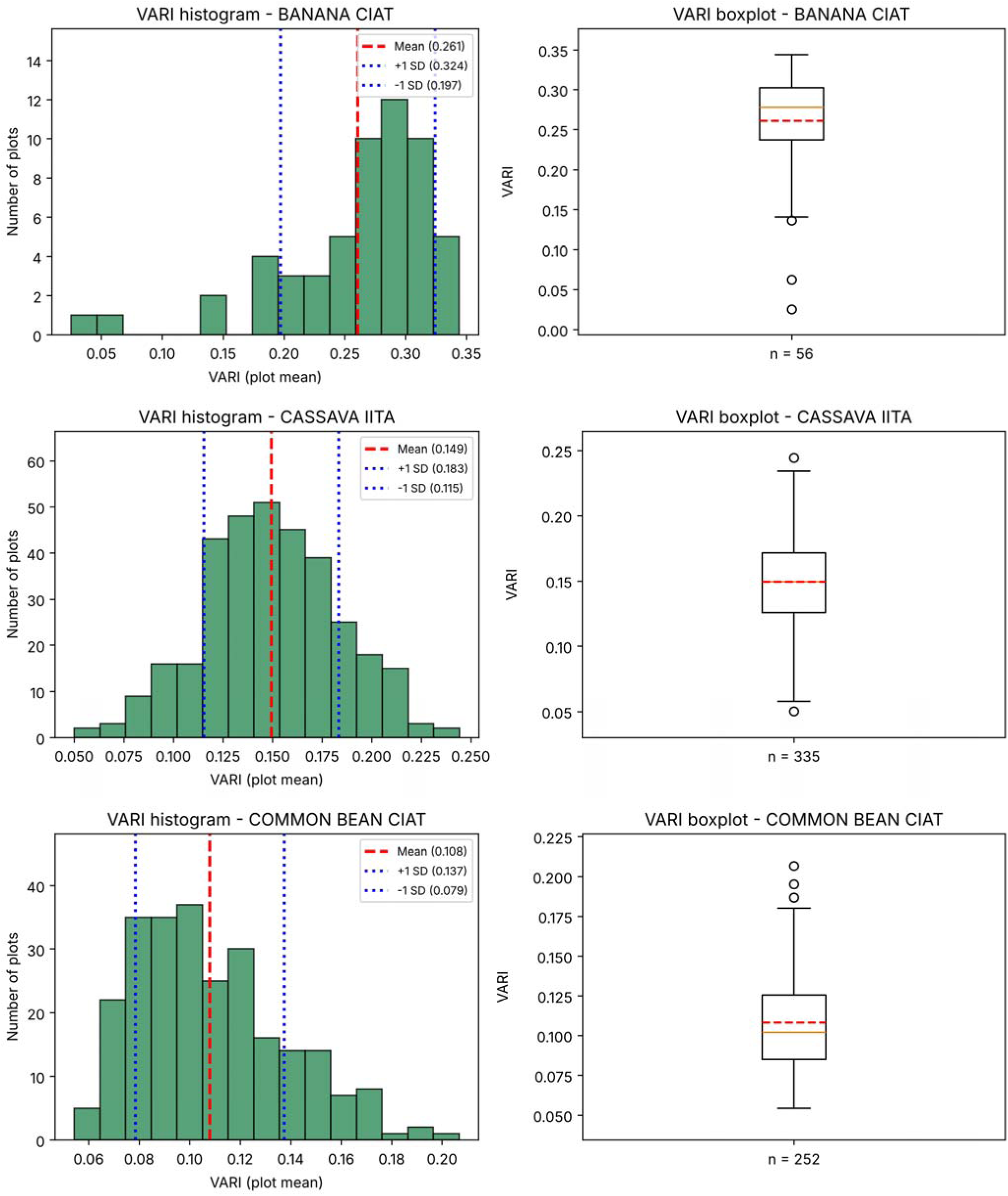
Distribution of VARI values across all evaluated crops.

**Table 8.**
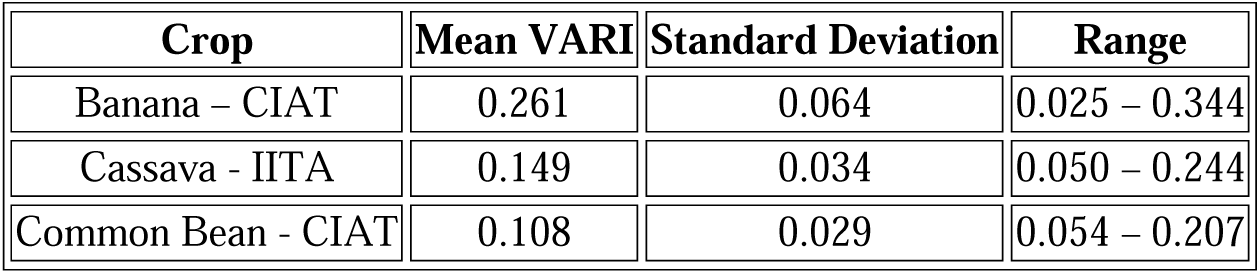
Summary of VARI by crop.

#### 3.3.4 Plot Quality Index

The extracted structural and physiological indicators were integrated into the Plot Quality Index (PQI) through a weighted aggregation of the four indicators described in Sections 3.3.1–3.3.3. The scoring and weighting procedure is defined in Section 2.4.6. The resulting score is expressed both as a continuous percentage and as a qualitative class, so that plots can be ranked continuously for selection or triaged categorically for field intervention.

Representative examples of the final PQI outputs for banana are presented in Figure 13, and example per-plot outputs for banana, cassava, and common bean are provided in Tables 9, 10, and 11, respectively. Figure 13 illustrates three banana plots representing different quality classes. Plot 11 was classified as Excellent (PQI = 93.75%), combining complete plant establishment with low spatial variability (CV = 21.1%), minimal weed coverage (3.4%), and high canopy greenness (VARI = 0.263). Plot 24, classified as Good (PQI = 67.5%), also exhibited complete establishment; however, its weed coverage was the highest among the examples (21.5%) and plant size was more heterogeneous (CV = 37.3%), lowering its overall score. In contrast, Plot 20 was classified as Moderate (PQI = 56.25%), mainly because of reduced plant establishment (stand score = 2, i.e., 50–69% of the expected plants), despite low weed coverage (4.7%) and moderate spatial variability (CV = 29.3%).

**Figure 13.**
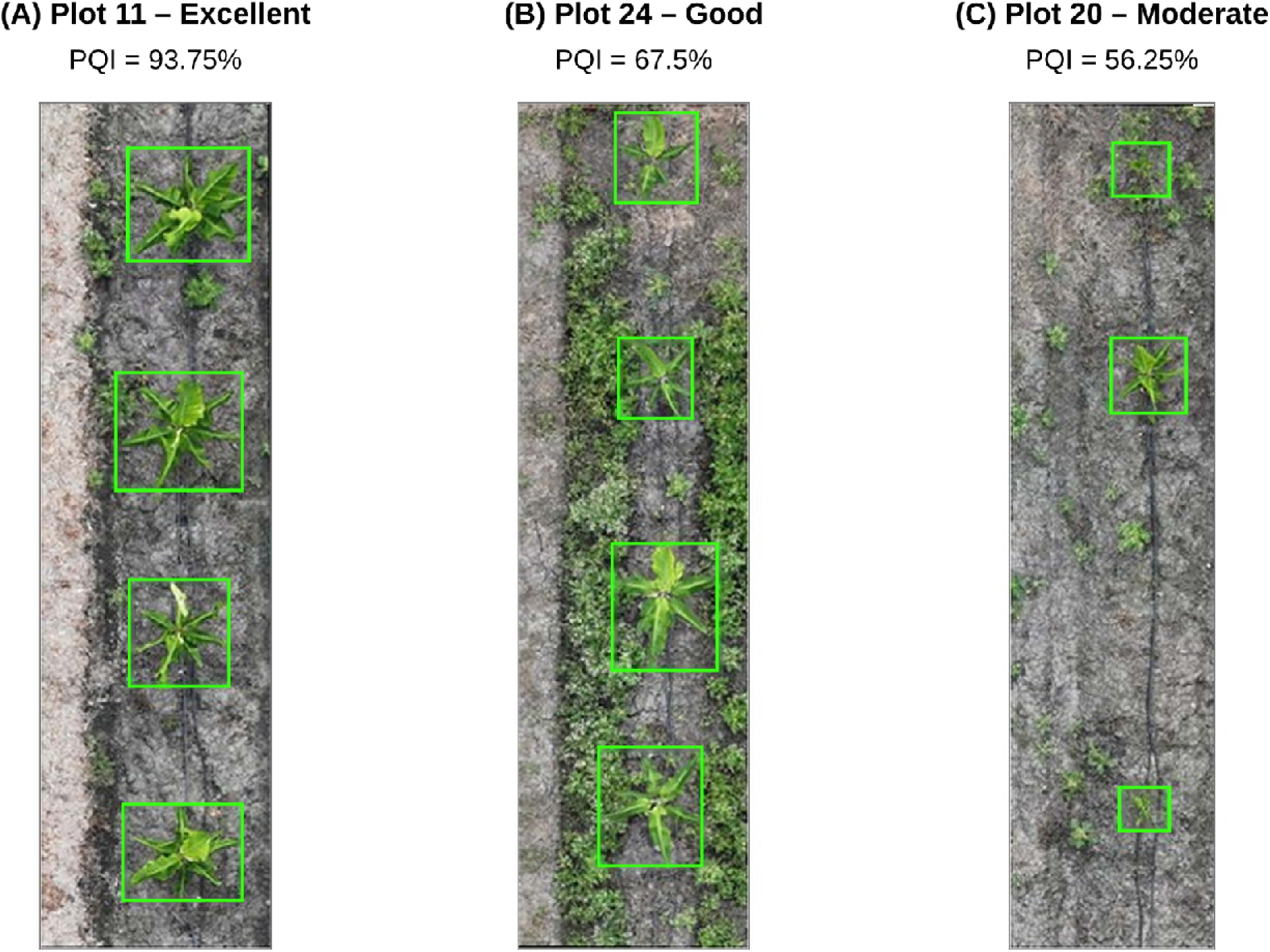
Representative UAV-derived RGB images of banana plots representing three Plot Quality Index (PQI) classes. (A) Plot 11, classified as Excellent (PQI = 93.75%); (B) Plot 24, classified as Good (PQI = 67.5%); and (C) Plot 20, classified as Moderate (PQI = 56.25%).

**Table 9.** Example of output metrics of the proposed banana plot quality assessment pipeline.

| Plot ID | Stand (%) | CV Area (%) | Weed (%) | VARI | PQI (%) | Quality |
|---|---|---|---|---|---|---|
| Plot_5 | 100 | 26.02 | 1.67 | 0.322 | 87.5 | Excellent |
| Plot_11 | 100 | 21.11 | 3.36 | 0.263 | 93.75 | Excellent |
| Plot_17 | 100 | 25.15 | 3.43 | 0.343 | 87.5 | Excellent |
| Plot_24 | 100 | 37.30 | 21.49 | 0.236 | 67.5 | Good |
| Plot_38 | 100 | 35.94 | 7.35 | 0.160 | 77.5 | Good |
| Plot_40 | 100 | 56.87 | 8.13 | 0.180 | 71.25 | Good |
| Plot_20 | 40 | 29.30 | 4.65 | 0.174 | 56.25 | Moderate |
| Plot_50 | 40 | 18.74 | 16.3 | 0.329 | 57.5 | Moderate |

**Table 10.** Example of Output metrics of the proposed cassava plot quality assessment pipeline.

| Plot ID | Stand (%) | CV Area (%) | Weed (%) | VARI | PQI (%) | Quality |
|---|---|---|---|---|---|---|
| Plot_48 | 100 | 9.64 | 7.15 | 0.166 | 90 | Excellent |
| Plot_76 | 100 | 22.26 | 5.78 | 0.173 | 83.75 | Excellent |
| Plot_96 | 100 | 22.79 | 1.60 | 0.135 | 83.75 | Excellent |
| Plot_137 | 100 | 13.50 | 5.74 | 0.154 | 90 | Excellent |
| Plot_145 | 100 | 29.19 | 2.67 | 0.142 | 77.5 | Good |
| Plot_169 | 100 | 37.27 | 5.81 | 0.112 | 72.5 | Good |
| Plot_174 | 80 | 38.23 | 8.15 | 0.154 | 68.75 | Good |
| Plot_248 | 40 | 21.63 | 6.86 | 0.136 | 52.5 | Moderate |
| Plot_275 | 40 | 44.41 | 7.36 | 0.162 | 45 | Moderate |
| Plot_318 | 80 | 47.75 | 5.23 | 0.115 | 57.5 | Moderate |

**Table 11.** Example of Output metrics of the proposed common bean plot quality assessment pipeline.

| Plot ID | Stand (%) | CV Area (%) | Weed (%) | VARI | PQI (%) | Quality |
|---|---|---|---|---|---|---|
| Plot_64 | 100 | 29.38 | 3.00 | 0.082 | 77.50 | Good |
| Plot_81 | 80 | 32.36 | 4.08 | 0.160 | 73.75 | Good |
| Plot_224 | 100 | 31.37 | 34.84 | 0.099 | 62.5 | Good |
| Plot_7 | 60 | 27.88 | 5.04 | 0.156 | 60.00 | Moderate |
| Plot_232 | 40 | 35.26 | 10.43 | 0.140 | 41.25 | Moderate |
| Plot_245 | 60 | 29.03 | 47.65 | 0.073 | 35.00 | Poor |
| Plot_251 | 20 | 43.41 | 26.79 | 0.093 | 21.25 | Poor |

These examples illustrate how the PQI integrates multiple indicators of plot quality rather than relying on plant establishment alone. Despite having a complete plant stand, Plot 24 received a lower score than Plot 11 due to higher weed pressure and greater variability in plant size. Conversely, the relatively clean and uniform Plot 20 was penalized mainly by establishment failure. Thus, adequate plant populations do not necessarily correspond to high overall plot quality, and good scores in individual indicators cannot compensate for a deficient stand.

Beyond these illustrative cases, the index was computed for all 644 evaluated plots (banana, CIAT, n = 56; cassava, IITA, n = 336; common bean, CIAT, n = 252). Across the full population, PQI averaged 67.8 ± 14.0% and spanned 8.8–100.0%. Its distribution differed markedly among crops (Figure 14). Banana attained the highest mean (81.0 ± 11.7%; range 53.7–100.0%), with most plots in the Excellent class. Cassava followed (73.8 ± 10.7%; 8.8–95.0%), with most plots in the Good class and a long lower tail driven by two isolated plots. Common bean recorded the lowest mean (56.7 ± 10.6%; 26.3–77.5%), with most plots in the Moderate class. When each plot was mapped to its quality class, the pooled distribution was 19.7% Excellent, 48.4% Good, 28.7% Moderate, 3.0% Poor, and 0.2% Very Poor. The composition varied strongly among crops: banana was dominated by Excellent plots (62.5% Excellent, 28.6% Good, 8.9% Moderate, none below Moderate); cassava by Good plots (64.9% Good, 27.4% Excellent, 7.1% Moderate, and only two plots below Moderate); and common bean by Moderate plots (61.9% Moderate, 31.0% Good, 7.1% Poor, no Excellent). To summarize plot condition on a single ordinal scale, each class was scored (Poor = 1, Moderate = 2, Good = 3, Excellent = 4, with the single Very Poor plot grouped into Poor). Mean scores were 3.54 (SD = 0.66) for banana, 3.19 (SD = 0.58) for cassava, and 2.24 (SD = 0.57) for common bean.

**Figure 14.**
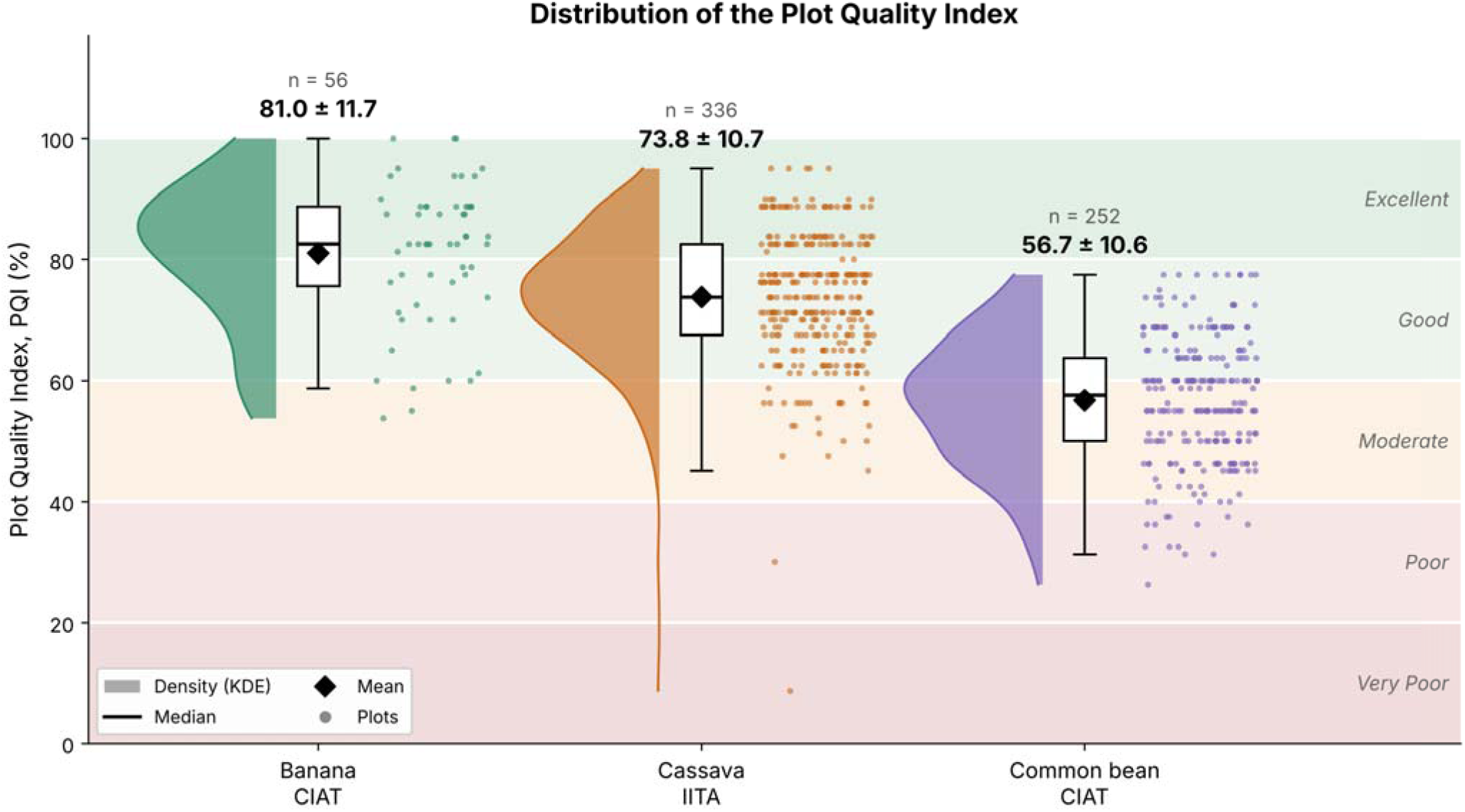
Distribution of the Plot Quality Index (PQI, %) across plots for each crop (n = 644). Half-violins show kernel density estimates; boxes show the median and interquartile range; diamonds show the mean; dots show individual plots; and background bands indicate the quality-class ranges.

The indicator scores help explain these differences. The lower PQI of common bean was driven mainly by plant establishment: only 3.6% of bean plots achieved a complete stand, compared with 96.4% in banana and 68.5% in cassava, and 21.8% of bean plots had less than 70% of the expected plants. Weighted by its contribution to the index, plant stand accounted for about 16 of the 24 percentage points separating common bean from banana, followed by greenness (about 8 points). Weed pressure did not account for this difference, as mean weed coverage in common bean (7.51%) was comparable to that of banana (8.58%), whereas cassava plots showed considerably lower infestation (1.43%) (Table 7). In both banana and common bean, however, weed coverage reached values above 40% in individual plots, indicating that weed pressure was locally relevant for plot quality. In cassava, the main limiting factor was spatial uniformity, with the highest mean coefficient of variation of plant area (41.4%). Banana and common bean were evaluated at the same station (CIAT) yet differed by about 24 percentage points in mean PQI, indicating that the differences reflect crop- and trial-specific establishment conditions rather than location alone. However, because each crop was evaluated at a single site, crop and site effects cannot be fully separated. In addition, the greenness score relies on fixed VARI thresholds, while absolute VARI values are not directly comparable across crops (Section 3.3.3); banana showed the highest mean VARI (0.261), compared with 0.149 in cassava and 0.108 in common bean (Table 8), so part of the cross-crop difference, particularly the high greenness scores of banana, may reflect crop- and acquisition-specific differences in the index rather than true differences in vigor. Reporting the index across the entire plot population, rather than for selected examples, confirms that the framework discriminates plot condition consistently at trial scale and that the intermediate classes are not driven by a small number of outlier plots.

The proposed framework extends beyond plant detection by enabling the extraction of agronomically meaningful indicators at the plot level. By integrating object detection, segmentation, and spectral analysis, the pipeline transforms raw RGB imagery into a structured assessment of crop establishment and early growth conditions. The complete workflow, including intermediate outputs and final scoring, is illustrated in Figure 15. Starting from the input orthomosaic, individual plots are delineated and processed independently. Plant detection is performed using the YOLO11s model, which provides both the spatial localization and the count of individual plants within each plot. These detections are subsequently refined through segmentation with SAM, which generates pixel-level masks of crop regions. This step enables the transition from discrete object detection to spatially explicit, area-based analysis, forming the basis for downstream metric extraction.

**Figure 15.**
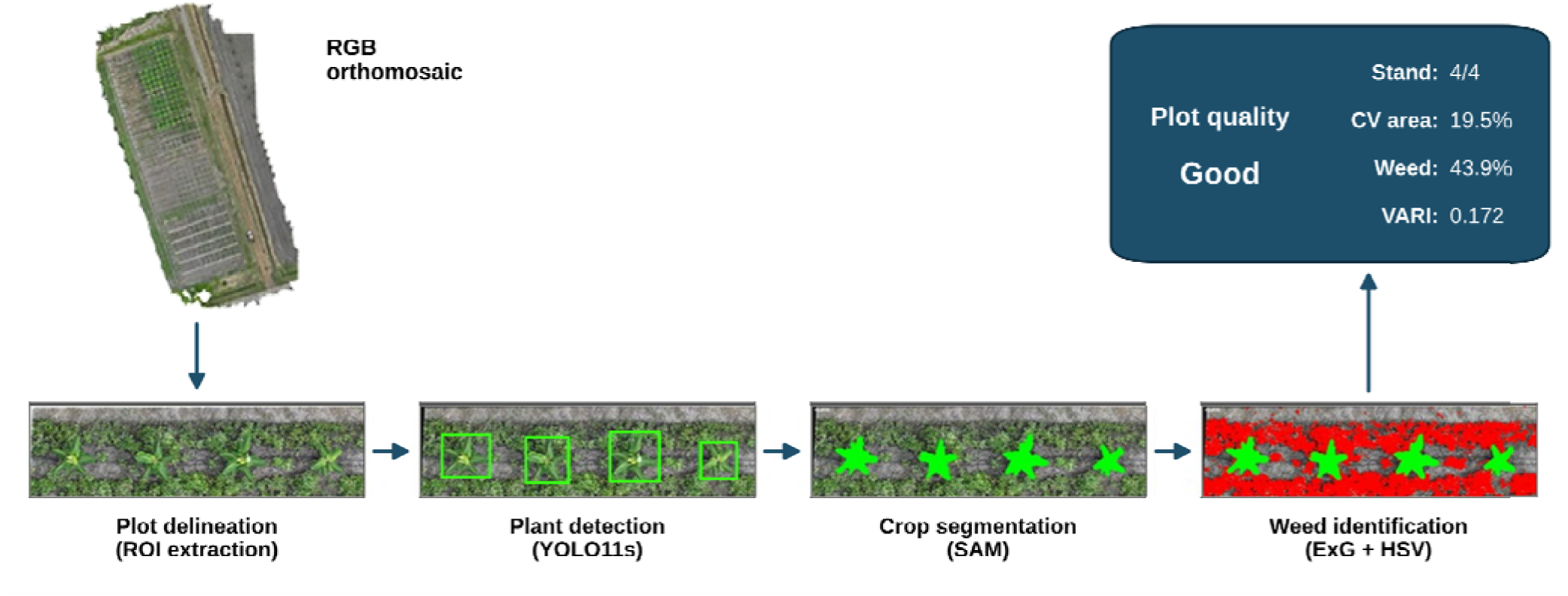
Overview of the proposed pipeline for plot-level quality assessment.

Building upon these outputs, multiple agronomic indicators are derived to characterize crop status. Plant stand is computed as the ratio between detected plants and the expected number per plot, serving as a direct indicator of establishment success. Spatial uniformity is quantified using the coefficient of variation of plant areas extracted from the segmentation masks, capturing intra-plot variability in plant development. Weed presence is estimated by identifying vegetated pixels through combined spectral filtering and excluding crop regions using the segmentation masks, thereby isolating non-crop vegetation. Crop greenness is assessed using the VARI index, computed exclusively over plant pixels so that the metric reflects crop vigor while minimizing background interference. Rather than relying on a single indicator, the framework integrates these complementary metrics into a unified plot-level assessment, in which variations in plant stand, spatial uniformity, weed pressure, and greenness are jointly reflected in the final quality classification.

An example of the complete output is shown in Figure 15, where plant detection, crop segmentation, weed identification, and the final plot-level evaluation are visually integrated within a single workflow. The corresponding per-plot outputs are reported for banana (Table 9), cassava (Table 10), and common bean (Table 11). The reliability of these metrics is closely linked to early-stage crop conditions, where individual plants remain visually separable and spatially distinct. Under these conditions, detection and segmentation can reliably delineate individual plants, enabling robust estimation of the derived indicators, although detection accuracy remained lower for common bean (Section 3.1). As crop development progresses and canopy overlap increases, the separation between individual plants becomes less defined, introducing ambiguity in both the detection and segmentation stages. These effects can propagate to downstream metrics, particularly those related to plant count and uniformity. By focusing on early growth stages, the proposed framework supports consistent and reliable metric extraction across diverse field conditions.

This approach bridges the gap between low-level computer vision outputs and high-level agronomic interpretation, positioning the framework as a practical tool for early-stage crop monitoring and decision support.

The limiting factor differed among crops. In banana (Table 9), plots with complete establishment still fell to the Good class when the coefficient of variation exceeded 40% or weed coverage exceeded 15%, as in Plot_40 (CV = 56.9%; PQI = 71.25%) and Plot_24 (weed coverage = 21.5%; PQI = 67.5%). In cassava (Table 10), spatial uniformity was the main limiting factor. Plot_48 and Plot_169 both had complete establishment and similar weed coverage (7.2% and 5.8%), yet Plot_48 was classified as Excellent (PQI = 90%), whereas Plot_169 was only Good (PQI = 72.5%) because of its much higher variability in plant size (CV = 37.3% vs. 9.6%) and lower canopy greenness (VARI = 0.112 vs. 0.166). Similarly, Plot_318 retained a high stand score but fell to the Moderate class (PQI = 57.5%) due to the highest coefficient of variation among the cassava examples (CV = 47.8%). In common bean (Table 11), weed pressure alone could reduce a fully established plot to the lower end of the Good class (Plot_224; weed coverage = 34.8%; PQI = 62.5%), while the lowest score among the bean examples (Plot_251, 21.25%, Poor) was driven primarily by establishment failure (stand score = 1, i.e., less than 50% of the expected plants), compounded by the highest coefficient of variation recorded in that crop (43.4%) and high weed coverage (26.8%).

## 4 DISCUSSION

### 4.1 Lightweight AI Models Enable Robust Early-Stage Crop Detection and Counting

The results demonstrate that lightweight deep learning architectures can provide highly accurate and computationally efficient crop detection during early vegetative growth. Across banana, cassava, and common bean datasets, the YOLOv11s model consistently achieved performance comparable to or better than larger network variants while maintaining lower computational complexity. These findings indicate that increasing model capacity does not necessarily improve detection performance under early-stage crop conditions, where individual plants remain spatially distinct and canopy architecture is relatively simple. Instead, lightweight models appear sufficient to capture the discriminative visual features required for reliable plant localization while reducing the risk of overfitting associated with larger networks.

A key aspect of the proposed framework is its focus on early crop development. At this stage, individual plants remain spatially separated, allowing accurate object detection and segmentation. This observation agrees with previous studies demonstrating that UAV-based plant counting is most reliable during early vegetative growth before canopy closure occurs (Koh et al., 2019). As canopy expansion progresses, neighboring plants increasingly overlap, reducing the ability of both deep learning and conventional image analysis methods to distinguish individual plants (Günder et al., 2022). Consequently, canopy closure introduces ambiguity in object detection and segmentation, particularly under dense vegetation (Bazrafkan & Hoyos-Villegas, 2026; Pathak et al., 2022). Because downstream metrics such as plant stand and spatial uniformity directly depend on accurate plant localization, performing plot quality assessment during early growth stages maximizes the reliability of subsequent agronomic analyses.

### 4.2 Generalization Across Crops and Environment

One of the principal strengths of the proposed framework is its ability to maintain stable performance across multiple crops and heterogeneous field environments. Many existing UAV-based artificial intelligence models are developed using single-crop datasets collected under relatively homogeneous experimental conditions, limiting their applicability to broader agricultural scenarios (Ma et al., 2023; Stiller et al., 2024). In contrast, the proposed framework demonstrated robust performance across banana, cassava, and common bean, despite substantial differences in canopy architecture, planting geometry, soil background, and illumination conditions. Furthermore, the cassava detection model successfully generalized between geographically distinct experimental sites, indicating that the model captures biologically meaningful plant features rather than memorizing field-specific characteristics.

Generalization across diverse environments is particularly important for operational phenotyping systems because breeding and agronomic experiments are routinely conducted across multiple locations with contrasting environmental conditions. Stable detection performance under these conditions enables standardized phenotyping across experiments and reduces the need for repeated model retraining. Such robustness supports the broader objective of developing scalable AI-assisted phenotyping platforms that can be deployed across research stations, breeding programs, and farmer-managed trials with minimal site-specific adaptation.

Another important contribution of this study is its demonstration across multiple CGIAR mandate crops and both breeding and agronomic trials. Unlike many existing UAV-based phenotyping studies that focus on a single crop or application (Bhandari et al., 2023; Koh et al., 2019; Oehme et al., 2026; Sandoval-Pillajo et al., 2025), the proposed framework was evaluated using banana, cassava and common bean datasets collected under contrasting environmental conditions. This demonstrates the robustness, flexibility, and scalability of the Pheno-i platform, highlighting its potential as a standardized AI-powered decision-support tool for high-throughput field phenotyping across CGIAR breeding programs and agronomic research.

### 4.3 Integrating Computer Vision into Agronomic Intelligence

Although recent advances in UAV imagery and artificial intelligence have substantially improved high-throughput phenotyping, most existing studies focus on individual computer vision tasks, including automated plot extraction, plant stand counting, semantic crop segmentation, weed detection, and canopy vigor estimation. While these developments have significantly advanced digital agriculture, they generally address each component independently and do not provide a comprehensive evaluation of overall plot quality.

The principal innovation of the proposed framework lies in integrating these independent outputs into a unified agronomic evaluation. Rather than relying on isolated measurements, the framework combines plant stand, spatial uniformity, weed pressure, and visible canopy vigor into a single plot-level quality assessment. This multidimensional evaluation more closely reflects the way agronomists assess field experiments, where overall plot performance depends on the interaction of multiple establishment factors rather than a single variable.

Because the index aggregates plant stand, spatial uniformity, weed pressure and canopy vigor under a fixed weighting scheme, the factor that lowers a plot score is not the same in every crop: heterogeneous plant area dominated in cassava, establishment failure in bean, and a combination of spatial variability and weed cover in banana. A single score therefore remains agronomically interpretable across contrasting crops rather than being tied to one dominant trait.

The incorporation of SAM-based segmentation represents a key component of this integration (Oehme et al., 2026). By generating pixel-level crop masks, the framework extends beyond bounding-box detection and enables accurate estimation of plant area and spatial variability, which are essential for evaluating plant uniformity. Furthermore, combining segmentation with RGB-based spectral filtering provides effective separation between crop and non-crop vegetation, enabling practical weed identification using only RGB imagery (Sandoval-Pillajo et al., 2025). This is particularly important for operational phenotyping because RGB sensors remain the most accessible, affordable, and widely deployed imaging systems in agricultural UAV applications while still providing sufficient information for early-stage crop assessment.

Table 12 summarizes this contrast, positioning the proposed framework against typical task-specific UAV studies that address plot extraction, stand counting, weed detection, or canopy vigor in isolation.

**Table 12.** Conceptual comparision between task-specific UAV studies and the proposed integrated framework.

| **Capability** | **Typical task-specific UAV studies** | **Proposed framework** |
|---|---|---|
| RGB drone imagery | Commonly used | Included |
| Automated plot extraction | Available in some studies | Integrated |
| Plant detection / stand counting | Usually assessed as a separate task | Integrated |
| Weed estimation | Usually assessed as a separate task | Integrated |
| Canopy vigor estimation | Usually assessed as a separate task | Integrated |
| Composite Plot Quality Index | Non existing – Novelty of the study | Core output |
| Cross-crop demonstration | Often limited to one crop | Cassava, banana, and common bean |
| End-to-end automated workflow | Limited integration | Unified workflow |

### 4.4 Automated Plot Quality Assessment as a Digital Phenotyping Trait

Visual assessment of plot quality remains a routine practice in breeding and agronomic trials because poor crop establishment, uneven plant distribution, and excessive weed infestation directly influence the reliability of subsequent phenotypic measurements. However, visual scoring is inherently subjective, labor-intensive, and susceptible to observer variability. The proposed framework demonstrates that UAV imagery combined with artificial intelligence can provide an automated, quantitative, and standardized alternative for evaluating plot quality during early crop development.

Rather than relying on a single image-derived variable, the proposed Plot Quality Index integrates plant stand, spatial uniformity, weed pressure, and canopy greenness using a weighted aggregation strategy based on agronomic priorities established in the standard operating procedure (Nascimento et al., 2025). Consequently, plant establishment and spatial consistency contribute more strongly to the final score than secondary indicators such as weed coverage or greenness. As demonstrated in the results, this weighting strategy enables the framework to distinguish complex field conditions where plots with low weed infestation may still receive moderate PQI values because of poor emergence or non-uniform crop development. Such holistic assessment provides a more biologically meaningful representation of plot performance than approaches based on individual image-derived traits alone.

From a phenotyping perspective, automated plot quality assessment represents a novel digital trait that can be incorporated into routine UAV workflows. Identifying poor-quality plots before extracting morphological or physiological traits has the potential to improve data quality, reduce experimental noise, and increase the reliability of downstream statistical analyses in large-scale breeding programs.

### 4.5 Implications for Breeding and Agronomic Research

The proposed framework has broad applications beyond crop breeding and offers significant value for agronomic research. In breeding nurseries, missing plants, uneven emergence, lodging, or excessive weed pressure introduce unwanted experimental variation that can reduce the accuracy of genotype comparisons. Similarly, biofertilizer efficacy studies, microbial inoculant evaluations, fertilizer management experiments, and regenerative agriculture trials often assess hundreds of treatments across multiple environments, where variability arising from poor crop establishment can mask genuine treatment responses.

By automatically identifying and quantifying these sources of field variability, the proposed AI-powered framework enables researchers to distinguish true biological responses from experimental noise, thereby improving confidence in selecting superior genotypes, microbial inoculants, and nutrient management strategies. Because the methodology relies exclusively on standard RGB UAV imagery, it remains economically accessible for large-scale phenotyping programs where multispectral sensors may not be available (Sandoval-Pillajo et al., 2025).

Overall, this study demonstrates that combining lightweight deep learning detection, SAM-based segmentation, RGB spectral analysis, and agronomically informed quality scoring enables a comprehensive assessment of crop establishment at the plot level. The framework bridges the gap between computer vision outputs and practical field evaluation, providing an interpretable, scalable, and transferable solution for early-stage crop monitoring. As UAV phenotyping continues to expand within breeding programs and digital agriculture initiatives, automated plot quality assessment has the potential to become a standard quality-control component within high-throughput phenotyping pipelines, improving the reliability of experimental data and supporting more informed agronomic decision-making.

## 5. CONCLUSION

This study presents an AI-powered framework for automated plot-level quality assessment that integrates object detection, segmentation, and RGB spectral analysis into a unified agronomic evaluation system. The proposed methodology extends beyond conventional computer vision applications by transforming image-derived information into biologically meaningful indicators of crop establishment, including plant stand, spatial uniformity, weed pressure, and canopy vigor. These complementary metrics are combined into an interpretable Plot Quality Index that provides an objective and standardized assessment of field conditions during early crop development.

The AI framework demonstrated robust performance across multiple CGIAR mandate crops, including banana, cassava, and common bean, under diverse environmental conditions, highlighting its robustness and transferability across breeding and agronomic trials. The results further demonstrate that lightweight deep learning models, combined with SAM-based segmentation, provide an effective balance between detection accuracy and computational efficiency for early-stage UAV phenotyping. By relying exclusively on RGB imagery, the proposed approach offers a practical and cost-effective solution that can be readily adopted in research programs where advanced multispectral sensors are unavailable.

Beyond its methodological contribution, the framework has the potential to improve the quality and reliability of high-throughput phenotyping by providing automated quality control before downstream trait extraction. Early identification of poor plot establishment, non-uniform plant populations, and weed interference can reduce experimental noise and improve the interpretation of breeding, agronomic, and biofertilizer field trials. As UAV phenotyping continues to expand, automated plot quality assessment has the potential to become a standard preprocessing step for ensuring high-quality phenotypic data.

Future research should focus on extending the framework to later crop growth stages where canopy overlap becomes more pronounced, incorporating temporal analysis from repeated UAV flights, and evaluating the integration of additional sensing modalities such as multispectral and thermal imagery. Validation of the Plot Quality Index against expert field assessments across multiple crops and environments will further strengthen its applicability as a standardized digital phenotyping trait. Operational deployment through the CGIAR Pheno-i platform within the FAIRgrounds federated data and analytics infrastructure will facilitate scalable, FAIR-compliant plot quality assessment, supporting breeding and agronomic research programs across CGIAR research stations.

## ACKNOWLEDGMENTS

The authors gratefully acknowledge the Common Bean Breeding Program of the Alliance of Bioversity International and CIAT, and the Cassava Breeding Team at the International Institute of Tropical Agriculture (IITA), Ibadan, Nigeria, for facilitating the field trials used in this study. We also thank the Phenomics team for their valuable assistance with UAV-based data collection. This work was partially funded by Google.org.

## DATA AVAILABILITY

The datasets generated and/or analyzed during the current study are publicly available at: https://doi.org/10.5281/zenodo.25209928. This repository includes all processed data required to reproduce the results presented in this study.

## Abbreviations

AI: Artificial Intelligence
CIAT: International Center for Tropical Agriculture
CV: Coefficient of Variation
ExG: Excess Green index
IoU: Intersection over Union
mAP: mean Average Precision
RGB: Red–Green–Blue
SAM: Segment Anything Model
UAV: Unmanned Aerial Vehicle
VARI: Visible Atmospherically Resistant Index
YOLO: You Only Look Once.

